# Structural basis for intersubunit rotation in hibernating bacterial ribosomes

**DOI:** 10.64898/2026.12.02.770794

**Authors:** Lewis I. Chan, Karla Helena-Bueno, Samantha E. Snyder, Hollie Brotherton, Rebecca Lawn, Gabriel Demo, Sergej Djuranovic, Sergey V. Melnikov

## Abstract

It is well established that for protein synthesis to occur in living cells, ribosomes must continuously cycle between non-rotated and rotated conformations, which allows them to bind translation factors in an ordered manner and move along mRNA. However, little is known about ribosome conformations during stress and starvation, when ribosomes dissociate from mRNAs and associate with hibernation factor proteins to initiate the process of ribosome storage, known as ribosome hibernation. Here, we address this using single-particle cryo-EM of native complexes of hibernating ribosomes isolated from stationary-phase bacterial cells. We show that ribosomes bound to the hibernation factors HPF and RaiA retain the ability to adopt rotated conformations and are preferentially rotated in the human pathogen *Acinetobacter baumannii*, non-rotated in *Ralstonia pickettii*, and split between defined non-rotated and rotated states in *Escherichia coli*. Yet in all these species, hibernating ribosomes adopt a continuum of conformational states that differ in intersubunit rotation (up to ∼12°) and head swiveling (up to ∼6.5°), thereby exhibiting conformations compatible with the binding of ribosome recycling factors. Furthermore, we show that during head swiveling, the hibernation factors HPF/RaiA remain attached to the body of the small subunit, keeping its decoding center inaccessible to aminoglycoside antibiotics. Overall, our work improves our understanding of how a key molecular machine of the cell, the ribosome, engages with hibernation factor proteins, and suggests how these ubiquitous proteins can protect ribosomes while keeping them accessible to recycling factors, thereby allowing cells to recover rapidly once starvation and stress subside.

## INTRODUCTION

Like many other essential and complex macromolecular machines in the cell, the ribosome must undergo conformational changes to perform its biological function, protein synthesis. Specifically, during protein synthesis, the ribosome transitions between so-called non-rotated and rotated conformations: in the non-rotated conformation, the ribosome can recruit an aminoacyl-tRNA, which is used to elongate the nascent chain by one amino acid residue; once the new peptide bond is formed, the ribosome can spontaneously adopt the rotated conformation, in which it can recruit the protein EF-G that moves the ribosome to the next codon of the mRNA and restores the non-rotated conformation^1,2^. Because certain antibiotics block these transitions, the conformational cycle of the ribosome is viewed as a therapeutic target^3,4^. This cycle is also studied to understand how the mechanical motions of biological molecules translate into complex biology^2,5^.

However, in contrast to the well-studied conformational cycle of active ribosomes, much less is known about the native conformations of ribosomes in an idle state known as ribosome hibernation^6^. Previous studies have shown that, when cells experience starvation or persistent stress, their ribosomes dissociate from mRNAs and bind to proteins known as hibernation factors to initiate ribosome storage, typically called ribosome hibernation^7,8^. In most studied bacteria, ribosome hibernation is governed by members of the hibernation-promoting factor (HPF) protein family, although the mechanistic details differ across bacterial clades, and some clades possess additional hibernation factors^9^.

Most studied species use HPF as the sole hibernation factor: its N-terminal domain binds the tRNA- and mRNA-binding sites of the ribosome, and its C-terminal domain induces dimerization of hibernating ribosomes^10–14^. HPF thereby protects the ribosomal active sites, as well as part of the 30S surface, from nucleases^15–17^. By contrast, species such as *Escherichia coli* and some other γ-proteobacteria lack the C-terminal domain in HPF and possess an additional hibernation factor, ribosome modulation factor (RMF), so that HPF and RMF cooperate to induce ribosome dimerization^7,18,19^. Furthermore, *E. coli* encodes RaiA, a homolog of HPF that likely arose in γ-proteobacteria via gene duplication^9^ and that acts in a mechanistically similar manner, but without RMF, inducing hibernation of monomeric ribosomes^19–22^. As a result, *E. coli* relies on at least two co-occurring mechanisms of ribosome hibernation that are co-activated during stress: a monomeric mechanism driven by RaiA (likely more prevalent with ∼20,000 copies per cell), and a dimeric mechanism driven by HPF and RMF (both ∼4,000 copies per cell)^20–22^. Genetic studies revealed that deletion of even one of these hibernation factors reduces bacterial survival up to 1,000-fold during long-term starvation or stress^8,15–17,23^. However, we currently know very little about the conformational cycle of ribosome entry into and exit from hibernation.

This knowledge gap originates to a large extent from the fact that the pioneering structural studies of hibernating ribosomes were conducted by soaking crystals of vacant ribosomes with molecules of hibernation factors^21,22^. Because ribosomes in crystals adopted non-rotated states, it was implied that the obtained structures reflect the natural conformation of hibernating ribosomes. Subsequent studies observed that ribosome association with hibernation factors can induce local conformational changes or even rotation-like motions, but the nature and extent of this variability was not systematically characterized, largely due to limited resolution and the fact that hibernation factors are small (most are ∼10 kDa) and bind one of the most conformationally flexible regions of the ribosome, where the 30S head meets the 30S body and the 50S subunit, with each of these three parts being able to alter its shape and move relative to the others^12,13,24–32^. As a result, the conformational variability of hibernating ribosomes remains largely unexplored, and we do not know, for instance, the extent of their rotation, their preferential conformations, or how this rotation alters the structure of the hibernation-factor-binding site and the antibiotic-binding sites of the ribosome. Overall, this limits our understanding of how ribosomes enter, remain in, and exit hibernation, and whether this state can be targeted by drugs.

In this brief report, we address this problem by applying single-particle cryo-EM to describe the conformational variability of native complexes of hibernating ribosomes isolated from starving cells of three bacterial species, including the human pathogens *Acinetobacter baumannii* and *Ralstonia pickettii*, and *Escherichia coli*.

## RESULTS AND DISCUSSION

### Hibernating ribosomes exhibit rotation states comparable to translating ribosomes

To characterize the conformational variability of hibernating ribosomes, we grew *E. coli, R. pickettii* and *A. baumannii* to stationary phase, isolated their ribosomes, and assessed their structures using single-particle cryo-EM (**figs. S1–S8, data S1**). We chose to study the human pathogens *A. baumannii* and *R. pickettii* alongside *E. coli* because both these species were predicted to have the simplest hibernation machinery, with a short variant of HPF (lacking the C-terminal domain) as their only known hibernation factor^9^.

Using a combination of particle subtraction and 3D classification focusing on tRNA- and HPF/RaiA-binding sites, we then separated ribosome images into three classes, corresponding to hibernating ribosomes, translating ribosomes (possibly supporting residual protein synthesis in stationary-phase cells) and vacant ribosomes (likely produced during ribosome isolation, when some ribosomes lose hibernation factors ^12,27,33,34^) (**figs. S1–S3**). Consistent with previous studies, we found that hibernating ribosomes of *E. coli* formed two classes, corresponding to 100S dimers and 70S monomers. Our 100S class was small (∼11%, or 5,334 particles; **fig. S1**), which could have been caused by the known propensity of 100S dimers to dissociate into 70S particles during ribosome isolation^26^, as well as by the lower abundance of HPF compared with RaiA in our *E. coli* strain. We are also aware that our 70S particles were likely a mixture of 70S/RaiA and 70S/HPF complexes, because RaiA and HPF are similar in sequence, structure and size and cannot be readily separated by focused classification. In *A. baumannii* and *R. pickettii*, the ribosomes were monomeric, consistent with HPF in both these species lacking the C-terminal domain required for ribosome dimerization^9^.

Our initial reconstructions revealed that hibernating ribosomes from all three species were conformationally heterogeneous: in the consensus reconstruction, generated by averaging all particles, the 30S subunit appeared weak and blurred, especially for the head domain, but local refinement of the 50S subunit, the 30S head, and the 30S body revealed clearly defined features for rRNA and protein residues (**Fig. 1a, figs. S2 and S5–S7, data S1**). Thus, we found that, upon binding to the hibernation factors, ribosomes retain the ability to rotate the 30S subunit relative to the 50S subunit, and the 30S head retains a certain freedom to swivel relative to the 30S body — conceptually resembling the spontaneous rotation of translating ribosomes after peptide bond formation^1^.

**Fig 1.**
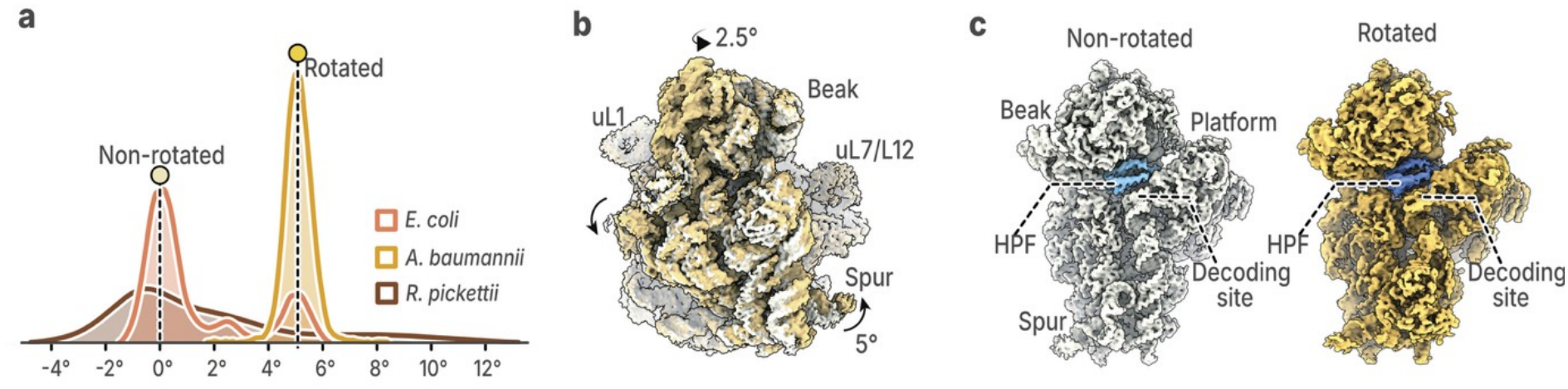
Rotation of hibernating ribosomes. (a-c) Characteristics of hibernating ribosomes isolated from stationary-phase *E. coli, A. baumannii* and *R. pickettii*. (**a**) Plot illustrating distribution of HPF/RaiA-bound ribosomes along the rotation states and demonstrating the ability of hibernating ribosomes to adopt rotated conformations that are comparable to spontaneous rotation of translating ribosomes. Rotation angles are shown relative to non-rotated *E. coli* ribosomes. (**b**) Superimposed cryo-EM maps for rotated and non-rotated states of hibernating ribosomes from *E. coli*. (**c**) Locally refined maps for the 30S ribosomal subunits in the 70S *E. coli* ribosome complex with the hibernation factors HPF/RaiA.

To characterize the extent of this apparent rotation and head swiveling, we performed 3D variability analysis on the hibernating ribosome particles from each species. We found that, in each case, the dominant motion (the first principal component) was a counterclockwise rotation of the 30S subunit relative to the 50S subunit. Along this component, particles populated a continuous range of rotational states, from the non-rotated conformation to a state rotated by ∼5.5° in *E. coli* or ∼9° in *R. pickettii*, with *R. pickettii* ribosomes residing mostly in the non-rotated state and *E. coli* ribosomes forming two large populations of non-rotated and rotated states. Strikingly, most of the hibernating ribosomes from *A. baumannii* were rotated (∼5°), indicating that this species likely stores its hibernating ribosomes in the rotated state.

We also observed that the subunit rotation was accompanied by head swiveling, corresponding to up to ∼1.5° (*A. baumannii*), ∼2.5° (*E. coli*) or ∼6.5° (*R. pickettii*) of swiveling (**Fig. 1b,c**). Thus, because a similar range of motions has previously been observed during the spontaneous intersubunit rotation of translating ribosomes following peptide bond formation, our results suggest that hibernating ribosomes can rotate to a similar extent as translating ribosomes in the pre-translocation state, which involves spontaneous transitions between the rotated and non-rotated states following peptide bond formation^44^.

### Intersubunit bridges in hibernating ribosomes

We next set out to determine the structures of hibernating ribosomes in the rotated and non-rotated conformations, to elucidate how rotation alters the intersubunit bridges and the local conformation of the ribosomal active sites. For *R. pickettii*, we could resolve the molecular structure of hibernating ribosomes only for the non-rotated state, and for *A. baumannii* only for the rotated state, because the less populated conformations were distributed across a continuum of rotational states, with no single conformation populated densely enough to allow atomic-level structure determination (**Figs. 1a** and **2, Table S1**). However, for *E. coli*, we could determine the structures of both, because one of the rotated conformations was sufficiently well populated (**Figs. 1a** and **2**).

We were aware that this approach is not ideal, since the hibernating ribosome population in *E. coli* contains a mixture of HPF and RaiA, and these two homologous proteins are notoriously difficult to distinguish in mixed populations via cryo-EM. We reasoned, however, that this system would be suitable for gaining insight into how intersubunit rotation alters the molecular contacts between ribosomal subunits and how it affects the overall position of the conserved HPF/RaiA backbone in the ribosomal mRNA channel. Therefore, we produced a high-resolution map for the most dominant rotated substate of *E. coli* ribosomes and built a corresponding atomic model.

To understand how the subunits of hibernating ribosomes remain attached during rotation, we compared their intersubunit bridges in the rotated and non-rotated states (**Fig. 2**). We found that, just as in translating ribosomes, rotation weakens bridges B1a–b, which connect the 30S head to the 50S central protuberance. This weakening likely explains the greater conformational heterogeneity of the 30S head in the rotated state of hibernating ribosomes.

**Fig 2.**
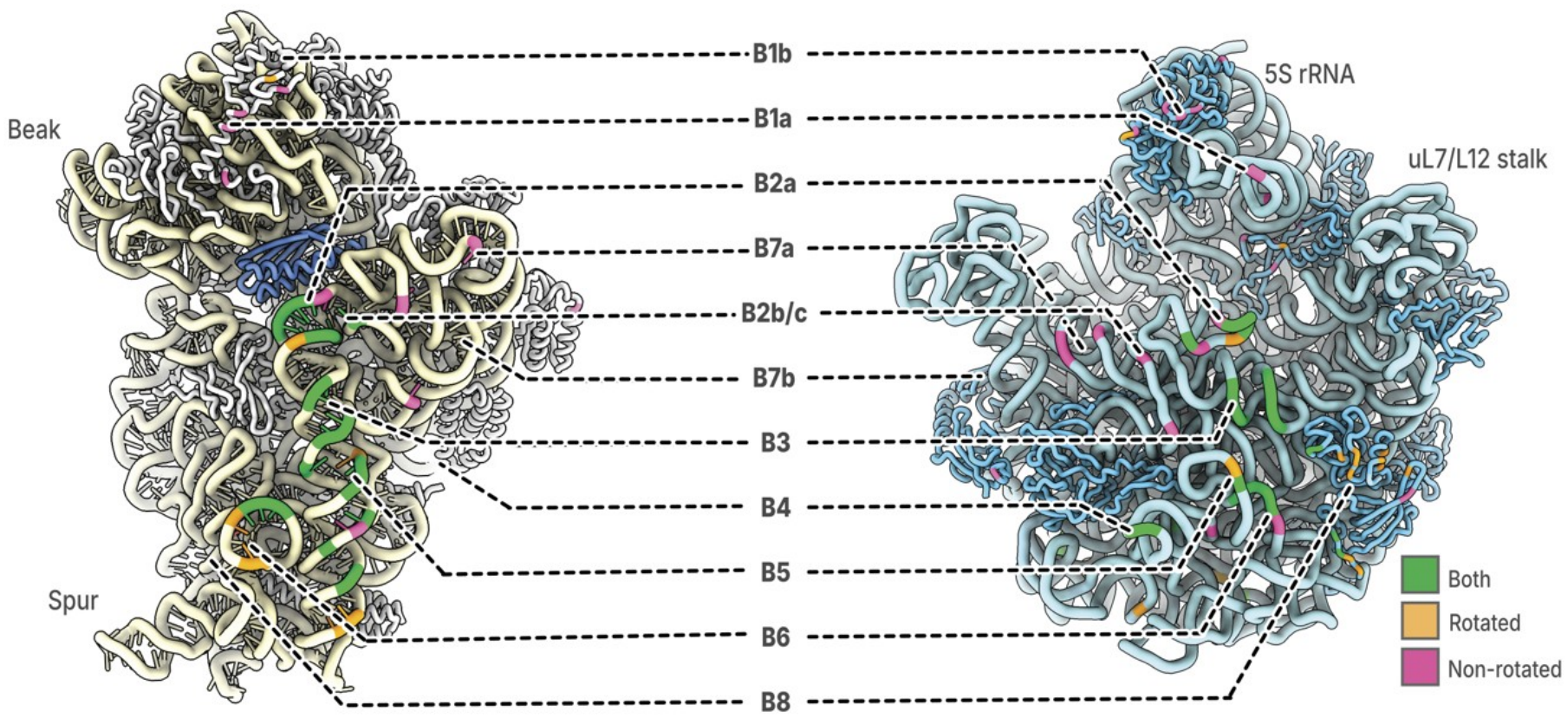
Intersubunit bridges in rotated and non-rotated hibernating ribosomes. The *E. coli* hibernating ribosome is shown as two separated subunits, viewed from the intersubunit interface, to compare intersubunit contacts in the rotated and non-rotated states.

At the same time, we observed that the weakening of head-to-central-protuberance contacts was accompanied by the emergence of a new contact on the opposite side of the 30S subunit, at the lower part of the 30S body of the rotated structure. There, helix h13 (residues 339–347) moved into contact with protein bL19, creating a new bridge, B6 (**Fig. 2**).

Thus, we found that rotation of hibernating ribosomes involves a “molecular seesaw”, in which the central bridges act as a pivot that keeps the subunits attached, while the contacts at the two ends alternate, with bridges B1a–b in the non-rotated state and bridge B6 in the rotated state. This observation indicates that the loss of head-to-central-protuberance contacts provides a greater degree of freedom for 30S head to swivel when hibernating ribosomes adopt the rotated conformation.

### HPF remains bound to the 30S body during head swiveling

We next used the obtained molecular models to determine how subunit rotation alters the HPF binding site in hibernating ribosomes. HPF was previously shown to comprise two α-helices packed against a single four-stranded β-sheet^21,35^. In the mRNA channel, the α-helices contact the decoding site in the 30S body, while the β-sheet contacts the head. Because HPF engages both the head and the body, we reasoned that head swivel should inevitably displace HPF relative to one or both regions.

To test this, we used our maps of hibernating *E. coli* ribosomes to compare HPF’s alignment with the head and the body. Although our map of the rotated complex lacked atomic-level detail for some segments of HPF, as well as for the head and platform of the 30S subunit, the protein backbones were clearly resolved, allowing us to dock the HPF structure into the rotated and non-rotated maps and compare the resulting models (**Fig. 3**). We found that, during head swiveling, HPF remained associated with the 30S body: body residues contacting HPF showed only minor conformational changes (RMSD 0.3 Å), whereas head residues contacting HPF shifted by ∼3 Å relative to the non-rotated structure.

**Fig 3.**
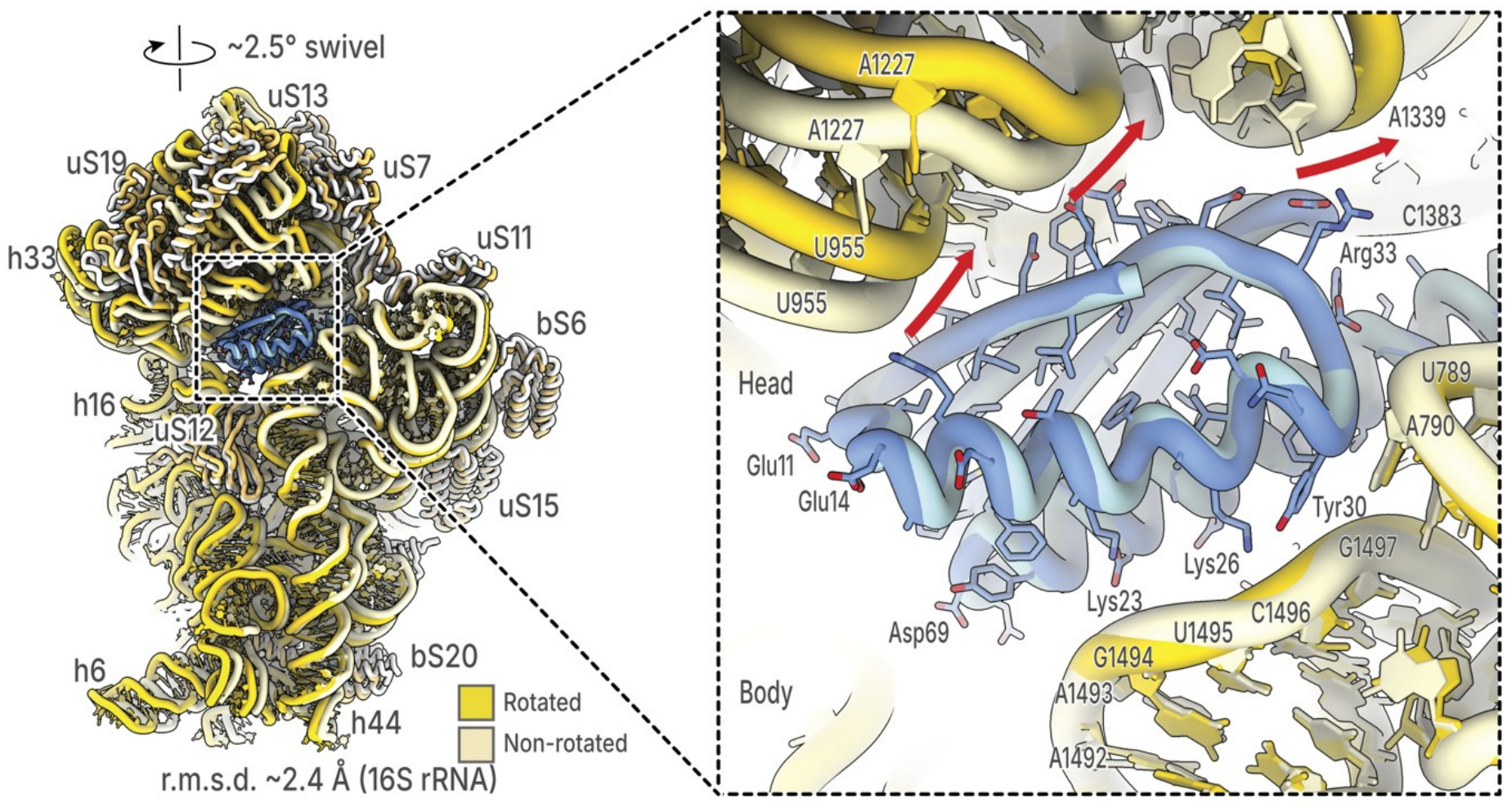
HPF remains attached to the 30S body during ribosome rotation. Comparison of the HPF-binding site in the rotated and non-rotated conformation of *E. coli* hibernating ribosomes illustrates that ribosome rotation occurs with a deformation of the 30S subunit, which includes its head swivel from 0 to 2.5 degrees. As a result, the shape of the HPF-binding interface is changed, with HPF remaining attached to the body but altering its contacts with the 30S head.

We further compared our models with a previously determined crystal structure in which HPF from *E. coli* was bound to *Thermus thermophilus* ribosomes^22^. In this structure, the head adopted a degree of swiveling intermediate between our non-rotated and rotated states (∼1.2°), but in all three structures, HPF remained aligned with the 30S body rather than the head. Together, these results indicate that HPF consistently remains bound to the 30S body as the head swivels, a structural feature that may explain how HPF is recruited to and released from the ribosome.

### The decoding site of rotated hibernating ribosomes remains inaccessible to drugs

We next compared the molecular structure of the decoding center in rotated and non-rotated hibernating ribosomes to determine its compatibility with aminoglycoside antibiotics. Previously, ribosome association with HPF/RaiA has been suggested to render the decoding center incompatible with aminoglycoside binding. Specifically, it was shown that the globule of HPF/RaiA forces 16S rRNA nucleotides A1492 and A1493 to remain stacked within helix h44, thereby occupying the binding site for aminoglycoside antibiotics^22,36^.

Our analysis revealed that, upon transition to the rotated state, the decoding center of hibernating ribosomes underwent subtle rearrangements, including partial loss of stacking between the residues in helices H69 of the 23S rRNA and h44 of the 16S rRNA, but the 16S rRNA nucleotides A1492 and A1493 remained buried in the helix h44 even in the rotated state, suggesting that the decoding site of hibernating ribosomes remains inaccessible to antibiotics even during subunit rotation.

To test this idea, we repeated our structural analyses by isolating ribosomes from *E. coli* in the presence versus absence of neomycin (5 µg/mL) (**Methods, figs. S4 and S8, Fig. 4**). Our focused classification revealed that neomycin-treated ribosomes contained essentially the same fraction of hibernating ribosomes as untreated samples (55 vs 49%), and neomycin molecules were observed only in vacant ribosomes. This analysis, along with the mutually exclusive binding of ribosomes to neomycin and HPF, supported the idea that HPF/RaiA block neomycin binding to the ribosome, and hibernating ribosomes do not expose the decoding center to aminoglycosides even in the rotated state, likely because the bases A1492 and A1493 remain in a conformation incompatible with antibiotic binding.

**Fig 4.**
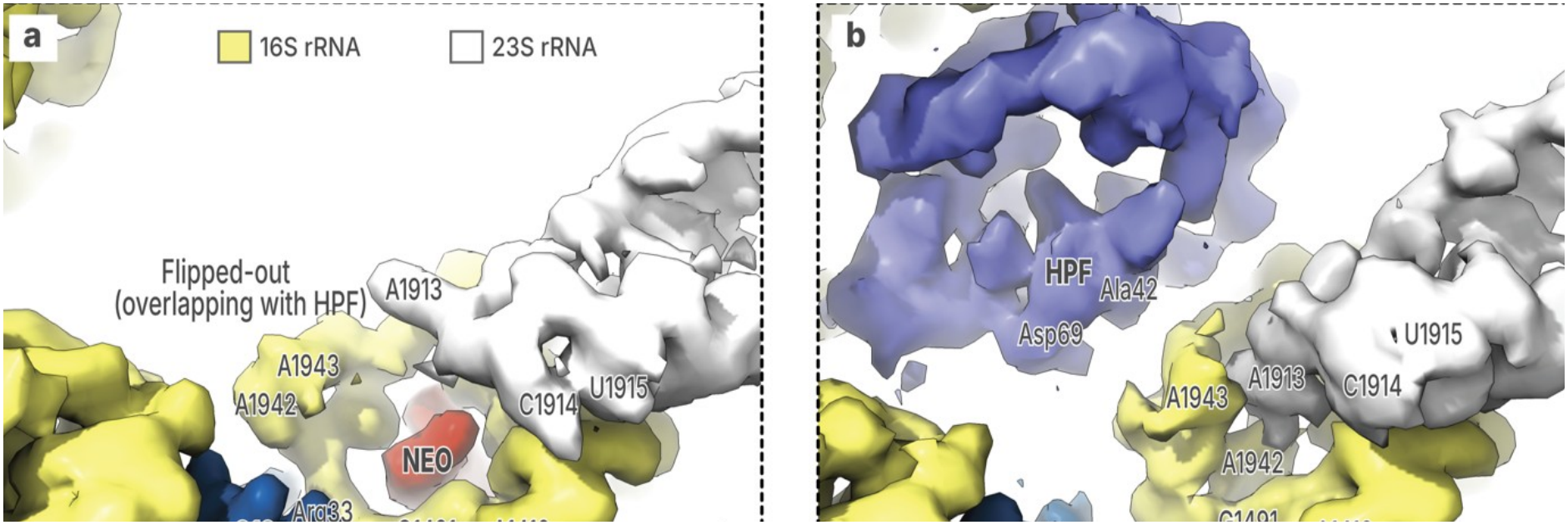
The decoding center of the rotated hibernating ribosomes remains inaccessible to antibiotics. Cryo-EM densities compare the decoding center of two classes observed in the sample of ribosomes isolated from *E. coli* treated with neomycin. **(a)** The HPF-depleted class illustrates the presence of neomycin (NEO) and the flipped-out conformation of the 16S rRNA nucleotides A1492 and A1493 that overlaps with the HPF-binding site. (**b**) The HPF-rich class illustrates the absence of neomycin and the closed conformation of the decoding center.

### Hypothetical reactivation mechanism of hibernating ribosomes

Currently, little is known about the conformational cycle that underlies ribosome entry into, maintenance of, and exit from the hibernating state. Our work provides mechanistic insight into this cycle by showing that hibernating ribosomes adopt degrees of rotation comparable to those of translating ribosomes. This finding may explain how hibernating ribosomes can be recycled by EF-G or HflX despite being bound to HPF/RaiA^37,38^. Both EF-G and HflX have been previously shown to preferentially engage rotated ribosomes (2–5°)^39–41^, and our data show that hibernating ribosomes access such conformations.

EF-G and HflX are both known to induce swiveling of the 30S head, which raises the possibility that head swivel could loosen the affinity of HPF on the ribosome. We therefore envision a scenario in which rotation of the hibernating ribosome makes it possible for the head to swivel and allows hibernating ribosomes to engage with EF-G or HflX. When either of these factors bind the ribosome, it seems likely based on previous reports that they should induce head swivel from ∼1.5–6.5° observed in our structures to 10–18° (**Fig. 5**). Structures of hibernating ribosomes show that this high degree of head swivel should inevitably break the contact between HPF/RaiA and the head, weakening its affinity for the small subunit and thereby promoting its release and reactivation of the ribosome (**Fig. 6**). We therefore speculate that, due to their impact on the ribosomal head swivel, the factors EF-G and HflX release hibernation factors simultaneously with dissociating hibernating 70S ribosomes into individual subunits. Overall, our work provides evidence of how hibernating ribosomes bound to the factors HPF/RaiA can remain accessible to recycling factors, and suggests how recycling factors can dissociate hibernation factors to switch ribosomes from storage to activity.

**Fig 5.**
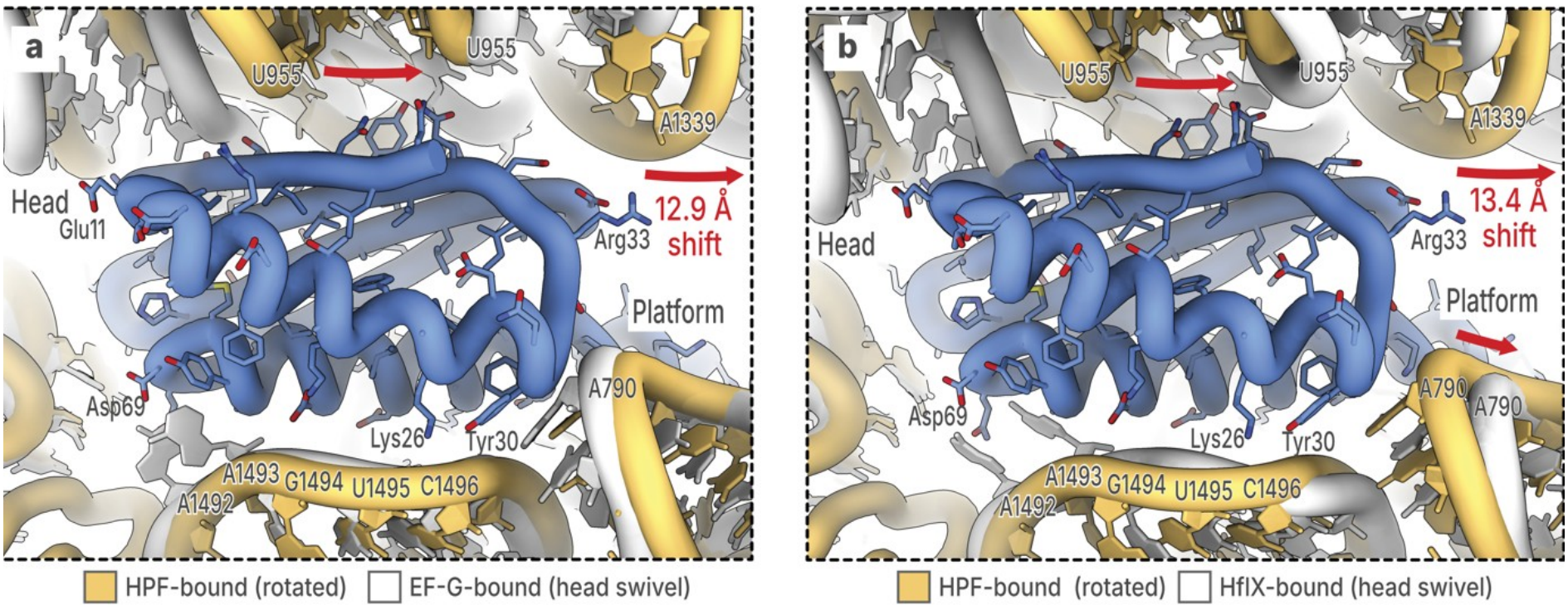
Comparison of the HPF-binding-site conformation in hibernating and translocating ribosomes. **(a)** Comparison of two structures of *E. coli* ribosomes bound to either HPF (rotated conformation observed in this study) or EF-G (PDB ID 4V7B). **(b)** Comparison of two structures of *E. coli* ribosomes bound to either HPF (rotated conformation) or HflX (PDB ID 8UU9). Both comparisons illustrate that 30S swiveling, observed during ribosome interaction with either EF-G or HflX, results in disintegration of the HPF-binding site into two segments separated by ∼13 Å.

**Fig 6.**
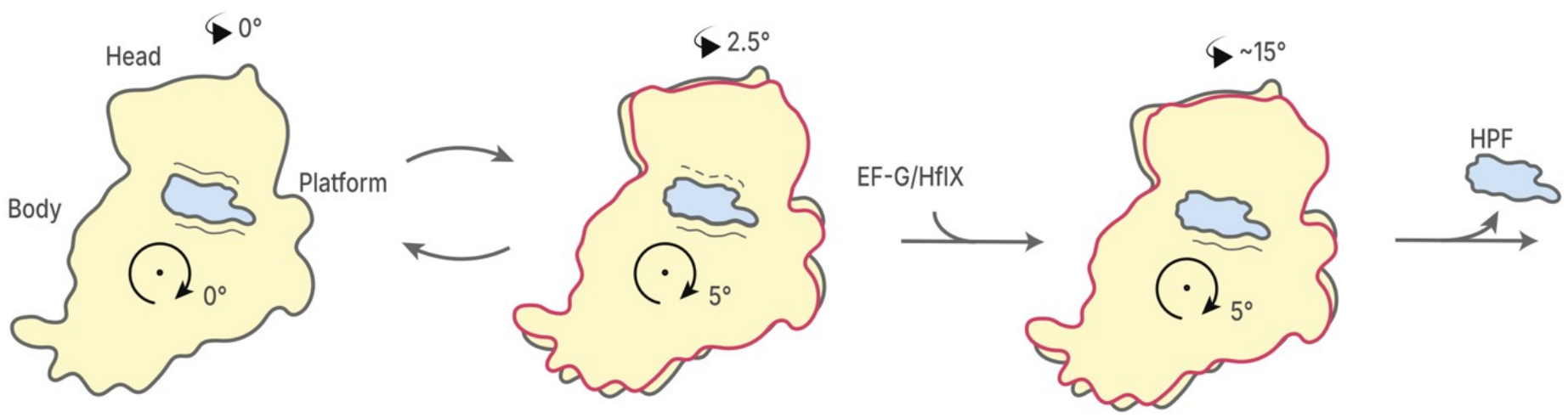
Hypothetical mechanism of reactivation of hibernating ribosomes. This study suggests that HPF/RaiA dissociation from the ribosome follows a mechanistic scenario in which rotation of the hibernating ribosome makes it possible for the head to swivel and also allows hibernating ribosomes to engage with EF-G or HflX. When either of these factors bind the ribosome, it seems likely based on previous reports that they should induce head swivel from ∼1.5–6.5° observed in our structures to ∼15°. If this reasoning is correct, HPF would likely lose its contacts with the head, weakening its affinity for the ribosome and promoting its release and reactivation of the ribosome.

## METHODS

### Bacterial biomass production

*E. coli* (strain K12) and *R. pickettii* (strain K-288) were obtained from the Leibniz Institute German Collection of Microorganisms and Cell Cultures (DSMZ). For both species, biomass was produced by growing cells in LB medium at 37 °C with shaking at 200 rpm until they reached the stationary phase, then maintaining them for 2 more days before harvesting. The cell culture (OD_600_ ∼2.5) was washed in buffer A (50 mM Tris-HCl pH 7.5, 20 mM magnesium acetate and 50 mM KCl) and transferred to 2 mL microcentrifuge tubes containing approximately 0.1 mL of 0.5 mm zirconium beads (Sigma-Aldrich BeadBug).

To isolate neomycin-treated ribosomes, *E. coli* cells were grown to stationary phase, and neomycin was added to a final concentration of 5 µg/mL neomycin sulfate. The cells were incubated for 2 days, then collected and used for ribosome isolation, which was identical to the ribosome isolation from non-treated cells, except that neomycin (5 µg/mL) was present in all purification buffers to ensure the continuous presence of this antibiotic and prevent its loss during ribosome isolation.

Clinically isolated *A. baumannii* cells were obtained from the CDC/FDA Antimicrobial Resistance Isolate Bank, *Acinetobacter baumannii* panel, AR Bank# 0295 (a gift from Dr. Jefferey Henderson at Washington University). These cells were grown from glycerol stocks as an overnight culture in 5 mL of LB medium at 37 °C with constant shaking at 200 rpm. One milliliter of the overnight culture was diluted into 25 mL of fresh LB medium and grown for 72 hours at 37 °C with constant shaking at 200 rpm. Cells were collected by centrifugation at 3,000 g, resuspended, and washed once with phosphate-buffered saline (PBS) before the cell pellets were frozen in a liquid nitrogen bath.

### Ribosome isolation

To lyse the cells of *E. coli* and *R. pickettii* for subsequent ribosome isolation, the pellets were rapidly resuspended in buffer A with DNase 1 (50 mM Tris-HCl pH 7.5, 20 mM magnesium acetate and 50 mM KCl and 4 U/mL) in a 1:2 ratio, transferred to ice-cooled 2 mL microcentrifuge tubes containing approximately 0.1 mL of 0.5 mm zirconium beads (Sigma-Aldrich BeadBug), and disrupted by shaking for 30 s x 3 at 6.5 m/s speed in a bead beater (Bertin Technologies Precellys 24 homogenizer). The sample was then centrifuged for 5 min at 16,000 x g to remove cell debris, and the resulting supernatant was collected and centrifuged for 1 min at 16,000 x g to remove the remaining debris.

*E. coli* and *R. pickettii* ribosomes were isolated by polyethylene glycol (PEG) precipitation, essentially as established previously^30,42^. The cleared supernatant was mixed with an aqueous solution of PEG 20,000 (25% w/v) at a 2:1 (v/v) ratio, incubated on ice for 5 min, and centrifuged at 16,000 × g for 5 min at 4 °C to pellet the ribosomes. The ribosome-containing pellet was resuspended in buffer A, divided into 10 µL aliquots, and flash-frozen in liquid nitrogen for subsequent structural analyses.

*A. baumannii* ribosomes were isolated by RAPPL protocol described by Erath et al.^43^. In brief, pelleted cells were lysed at 4°C pre-cooled 1ml of lysis buffer (25mM HepesKOH pH7.4, 50mM KCl and 10mM MgCl2, 1mM DTT, 2U/ml DNAseI and 20U/ml RNAseOUT) and transferred to chilled 2ml microcentrifuge tubes containing 0.3 ml of acid-washed glass beads (0.5mm diameter, Sigma-Aldrich). Cells were disrupted by shaking in Bead-Bug microtube homogenizer for 30 s × 4 at 4000/min. The sample was then centrifuged at 4°C for 5 min at 16,000 × g to remove cell debris. The resulting supernatant was collected and centrifuged for additional 5 min at 16,000 × g to remove the remaining debris. The cleared supernatant was mixed with 40ul of poly-L-Lysine magnetic beads (MCLab) previously washed in lysis buffer and incubated with rotation for 15 minutes at 4 °C. Unbound fraction was washed three times on a microfuge magnet using 250 µL of RAPPL wash buffer (25mM HepesKOH pH7.4, 50mM KCl and 10mM MgCl2, 20U/ml RNAseOUT). Magnetic beads were then resuspended in 50 µL of RAPPL elution buffer (25mM HepesKOH pH7.4, 50mM KCl and 10mM MgCl2, 20U/ml RNAseOUT and 2.5mg/ml poly-L-Glutamate (Sigma-Aldrich, P4761)) for 15 min at 4°C. Elution was repeated twice and each elution was kept separately.

### Cryo-EM data collection

To prepare ribosome samples for cryo-EM analyses, 8–10-μL aliquots of crude ribosomes were thawed on ice and loaded onto glow-discharged (20 mA, 60 s or 90 s, PELCO easiGlow) Quantifoil grids (R1.2/1.3, 200 mesh, copper), using 2 μL of the sample per grid. The grids were then blotted for 1 or 2 s at 100% humidity (using blotting force −5) and vitrified using liquid nitrogen-cooled ethane in a Vitrobot Mark IV (Thermo Scientific). The datasets were collected on a 300-kV Krios cryogenic electron microscope (Thermo Scientific) located at the electron Bio-Imaging Centre, Diamond Light Source, UK using the parameters detailed in Table S1. A total of 9,637 micrograph videos were recorded in aberration-free image shift mode using defocus targets between −2.4 and −0.9 μm with 0.3 μm interval.

### Cryo-EM data processing

The obtained cryo-EM datasets were processed using cryoSPARC v5.0.2 as summarized in **figs. S1–S8**. To analyze continuous conformational heterogeneity within the consensus refinement of the 70S and 100S ribosome particles, 3D variability analysis was performed using cryoSPARC v5.0.2. Particles were pooled from homogeneous refinement and subjected to 3D variability analysis with a solvent mask encompassing the entire particle. The analysis was run using a single-component linear subspace model, resolving 20 modes of variability, with a final filter resolution matching the expected limit of flexibility. The resulting trajectory along principal component 1 was visualized using a frame series to capture the principal direction of motion. To quantify intersubunit rotation and head swiveling, atomic models of the 50S subunit, the 30S body and the 30S head (16S rRNA residues corresponding to *E. coli* residues 921–1396) were fitted as rigid bodies into the maps of the non-rotated and rotated states (*E. coli* and *R. pickettii*) or into the 20 frames of the 3D variability trajectory along the first principal component (*A. baumannii*). Intersubunit rotation was then calculated as the total rotation angle of the 30S body after superposition of the 23S rRNA, and head swiveling as the total rotation angle of the 30S head after superposition of the 30S body. To compare the three species, all states were additionally superposed onto the non-rotated *E. coli* 70S ribosome using the 23S rRNA, and intersubunit rotation was measured relative to this reference.

## Data availability

Cryo-EM maps and atomic models reported in this study are available at https://drive.google.com/drive/folders/1MIbZfU6xtRvm4_6kphqOJ0i3fsxqv4L9?usp=sharing. Maps and models will be deposited in the EMDB and the PDB before publication.

## ACKNOWLEDGEMENTS

This work was funded by the Biotechnology and Biological Sciences Research Council (BB/T008695/1 and APP39176 to S.V.M.), the International Collaboration Award from the Royal Society, UK (ICA/R2/242249 to S.V.M.), and by NIGMS (R35GM161601 to S.D.) and NCI (U01CA305187 to S.D.).

## AUTHOR CONTRIBUTIONS

L.I.C., K.H.-B., S.S., S.D. and S.V.M. conceived the study. L.I.C. prepared ribosomes from *E. coli* and *R. pickettii*, and S.S. prepared ribosomes from *A. baumannii*. L.I.C. and K.H.-B. collected and processed the cryo-EM data. H.B. assisted with data analysis to define the degrees of ribosome rotation. R.L. performed treatment of hibernating ribosomes with antibiotics, including neomycin. G.D. contributed to the conceptualization and analysis of ribosome rotational states. S.D. and S.V.M. supervised and coordinated the work and secured funding. L.I.C., K.H.-B., S.S., S.D. and S.V.M. wrote the manuscript with input from all authors.

## REFERENCES

1. Frank, J. & Agrawal, R. K. A ratchet-like inter-subunit reorganization of the ribosome during translocation. Nature 406, 318–322 (2000).

2. Noller, H. F., Lancaster, L., Zhou, J. & Mohan, S. The ribosome moves: RNA mechanics and translocation. Nature Structural & Molecular Biology 24, 1021–1027 (2017).

3. Zhang, L. et al. The structural basis for inhibition of ribosomal translocation by viomycin. Proceedings of the National Academy of Sciences 117, 10271–10277 (2020).

4. Stanley, R. E., Blaha, G., Grodzicki, R. L., Strickler, M. D. & Steitz, T. A. The structures of the anti-tuberculosis antibiotics viomycin and capreomycin bound to the 70S ribosome. Nature Structural & Molecular Biology 17, 289–293 (2010).

5. Spirin, A. S. Ribosome as a molecular machine. FEBS Letters 514, 2–10 (2002).

6. Helena-Bueno, K., Chan, L. & Melnikov, S. Rippling life on a dormant planet: hibernation of ribosomes, RNA polymerases and other essential enzymes. Frontiers in Microbiology 15, 1386179 (2024).

7. Wada, A., Yamazaki, Y., Fujita, N. & Ishihama, A. Structure and probable genetic location of a” ribosome modulation factor” associated with 100S ribosomes in stationary-phase Escherichia coli cells. Proceedings of the National Academy of Sciences 87, 2657–2661 (1990).

8. Wada, A., Igarashi, K., Yoshimura, S., Aimoto, S. & Ishihama, A. Ribosome Modulation Factor: Stationary Growth Phase-Specific Inhibitor of Ribosome Functions from Escherichia coli. Biochemical and Biophysical Research Communications 214, 410–417 (1995).

9. Chan, L. I. et al. The evolutionary lifecycle of ribosome hibernation factors. bioRxiv 2025–11 (2025).

10. Yoshida, H. et al. The ribosome modulation factor (RMF) binding site on the 100S Ribosome of Escherichia coli. The Journal of Biochemistry 132, 983–989 (2002).

11. Ueta, M. et al. Conservation of two distinct types of 100S ribosome in bacteria. Genes to Cells 18, 554–574 (2013).

12. Beckert, B. et al. Structure of the Bacillus subtilis hibernating 100S ribosome reveals the basis for 70S dimerization. The EMBO Journal 36, 2061–2072 (2017).

13. Flygaard, R. K., Boegholm, N., Yusupov, M. & Jenner, L. B. Cryo-EM structure of the hibernating Thermus thermophilus 100S ribosome reveals a protein-mediated dimerization mechanism. Nat Commun 9, 4179 (2018).

14. Gohara, D. W. & Yap, M. F. Survival of the drowsiest: the hibernating 100S ribosome in bacterial stress management. Current Genetics 64, 753–760 (2018).

15. Prossliner, T., Gerdes, K., Sørensen, M. A. & Winther, K. S. Hibernation factors directly block ribonucleases from entering the ribosome in response to starvation. Nucleic Acids Research 49, 2226–2239 (2021).

16. Lipońska, A. & Yap, M.-N. F. Hibernation-promoting factor sequesters Staphylococcus aureus ribosomes to antagonize RNase R-mediated nucleolytic degradation. MBio 12, e00334–21 (2021).

17. Feaga, H. A., Kopylov, M., Kim, J. K., Jovanovic, M. & Dworkin, J. Ribosome Dimerization Protects the Small Subunit. Journal of Bacteriology 202, e00009–20 (2020).

18. Maki, Y., Yoshida, H. & Wada, A. Two proteins, YfiA and YhbH, associated with resting ribosomes in stationary phase Escherichia coli. Genes to Cells 5, 965–974 (2000).

19. Agafonov, D. E., Kolb, V. A. & Spirin, A. S. Ribosome-associated protein that inhibits translation at the aminoacyl-tRNA binding stage. EMBO reports 2, 399–402 (2001).

20. Yoshida, H. et al. YqjD is an inner membrane protein associated with stationary-phase ribosomes in Escherichia coli. J Bacteriol 194, 4178–4183 (2012).

21. Vila-Sanjurjo, A., Schuwirth, B.-S., Hau, C. W. & Cate, J. H. D. Structural basis for the control of translation initiation during stress. Nat Struct Mol Biol 11, 1054–1059 (2004).

22. Polikanov, Y. S., Blaha, G. M. & Steitz, T. A. How hibernation factors RMF, HPF, and YfiA turn off protein synthesis. Science 336, 915–918 (2012).

23. Basu, A. & Yap, M.-N. F. Ribosome hibernation factor promotes Staphylococcal survival and differentially represses translation. Nucleic Acids Research 44, 4881–4893 (2016).

24. Khusainov, I. et al. Structures and dynamics of hibernating ribosomes from Staphylococcus aureus mediated by intermolecular interactions of HPF. The EMBO Journal 36, 2073–2087 (2017).

25. Matzov, D. et al. The cryo-EM structure of hibernating 100S ribosome dimer from pathogenic Staphylococcus aureus. Nat Commun 8, 723 (2017).

26. Beckert, B. et al. Structure of a hibernating 100S ribosome reveals an inactive conformation of the ribosomal protein S1. Nature microbiology 3, 1115–1121 (2018).

27. Wells, J. N. et al. Structure and function of yeast Lso2 and human CCDC124 bound to hibernating ribosomes. PLOS Biology 18, e3000780 (2020).

28. Ehrenbolger, K. et al. Differences in structure and hibernation mechanism highlight diversification of the microsporidian ribosome. PLOS Biology 18, e3000958 (2020).

29. Nicholson, D. et al. Adaptation to genome decay in the structure of the smallest eukaryotic ribosome. Nat Commun 13, 591 (2022).

30. Helena-Bueno, K. et al. A new family of bacterial ribosome hibernation factors. Nature 626, 1125–1132 (2024).

31. Kumar, N., Sharma, S. & Kaushal, P. S. Cryo-EM structure of the mycobacterial 70S ribosome in complex with ribosome hibernation promotion factor RafH. Nature Communications 15, 638 (2024).

32. Majumdar, S. et al. A Novel Actinobacteria-Specific Ribosome Hibernation Factor in Mycobacterium tuberculosis. bioRxiv 2024–11 (2024).

33. McLaren, M. et al. CryoEM reveals that ribosomes in microsporidian spores are locked in a dimeric hibernating state. Nat Microbiol 8, 1834–1845 (2023).

34. Sharma, H., Jespersen, N., Ehrenbolger, K., Carlson, L.-A. & Barandun, J. Ultrastructural insights into the microsporidian infection apparatus reveal the kinetics and morphological transitions of polar tube and cargo during host cell invasion. PLOS Biology 22, e3002533 (2024).

35. Ye, K., Serganov, A., Hu, W., Garber, M. & Patel, D. J. Ribosome-associated factor Y adopts a fold resembling a double-stranded RNA binding domain scaffold. European Journal of Biochemistry 269, 5182–5191 (2002).

36. Li, Y. et al. Zinc depletion induces ribosome hibernation in mycobacteria. Proceedings of the National Academy of Sciences 115, 8191–8196 (2018).

37. Basu, A. & Yap, M.-N. F. Disassembly of the Staphylococcus aureus hibernating 100S ribosome by an evolutionarily conserved GTPase. Proceedings of the National Academy of Sciences 114, E8165–E8173 (2017).

38. Basu, A., Shields, K. E. & Yap, M.-N. F. The hibernating 100S complex is a target of ribosome-recycling factor and elongation factor G in Staphylococcus aureus. Journal of Biological Chemistry 295, 6053–6063 (2020).

39. Chen, J., Petrov, A., Tsai, A., O’Leary, S. E. & Puglisi, J. D. Coordinated conformational and compositional dynamics drive ribosome translocation. Nature Structural & Molecular Biology 20, 718–727 (2013).

40. Brilot, A. F., Korostelev, A. A., Ermolenko, D. N. & Grigorieff, N. Structure of the ribosome with elongation factor G trapped in the pretranslocation state. Proceedings of the National Academy of Sciences 110, 20994–20999 (2013).

41. Bhattacharjee, S. et al. Time resolution in cryo-EM using a PDMS-based microfluidic chip assembly and its application to the study of HflX-mediated ribosome recycling. Cell 187, 782–796.e23 (2024).

42. Ben-Shem, A. et al. The structure of the eukaryotic ribosome at 3.0 Å resolution. Science 334, 1524–1529 (2011).

43. Erath, J. et al. A rapid, simple, and economical method for the isolation of ribosomes and translational machinery for structural and functional studies. Nature Communications 16, 7185 (2025).

44. Ratje, A. H. et al. Head swivel on the ribosome facilitates translocation by means of intra-subunit tRNA hybrid sites. Nature 468, 713–716 (2010).

