## Supplementary material for "Structural basis for intersubunit rotation in hibernating bacterial ribosomes": SI File



sergej_djuranovic@brown.edu

sergey.melnikov@ncl.ac.uk

### Supplementary Figures


**Figure S1** | Cryo-EM data processing outline for *E. coli* ribosomes

**Figure S2** | Cryo-EM data processing outline for *R. pickettii* ribosomes

**Figure S3** | Cryo-EM data processing outline for *A. baumannii* ribosomes

**Figure S4** | Cryo-EM data processing outline for *E. coli* ribosomes, neomycin-treated

**Figure S5** | Validation of the cryo-EM maps of non-rotated and rotated 70S ribosomes bound to E-site tRNA and HPF or RaiA (a mixture of two proteins) from *E. coli*

**Figure S6** | Validation of the cryo-EM map of HPF-bound 70S ribosomes from *R. pickettii*

**Figure S7** | Validation of the cryo-EM map of HPF- and E-site-tRNA-bound 70S ribosomes from *A. baumannii*

**Figure S8** | Validation of the cryo-EM maps of HPF/RaiA-bound or neomycin-bound 70S ribosomes with E-site tRNA from neomycin-treated *E. coli*

**Figure S9 | Examples of cryo-EM density for individual protein chains**


### Supplementary Tables


**Table S1** | Cryo-EM data collection, refinement and validation statistics


### Supplementary Data


**Data S1** | Cryo-EM maps and atomic models

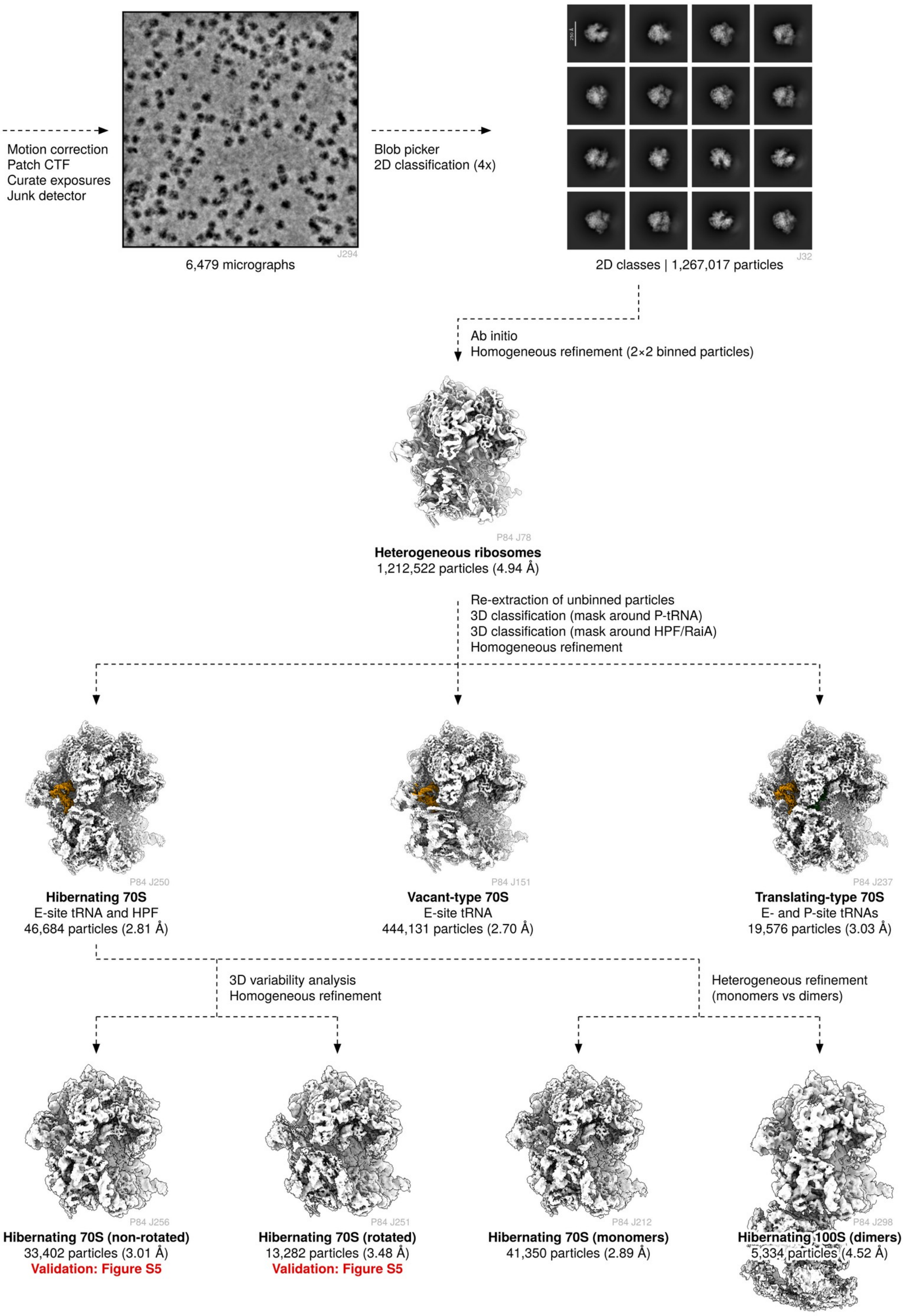



**Figure S1 | Cryo-EM data processing outline for *E. coli* ribosomes.** Micrographs (n = 6,479) were motion-corrected, CTF-corrected and curated, and particles were picked with a blob picker and cleaned by four rounds of 2D classification (1,267,017 particles). After ab initio reconstruction and homogeneous refinement of 2×2 binned particles (1,212,522 particles, 4.94 Å), particles were re-extracted without binning and subjected to two rounds of 3D classification, with masks around the P-site tRNA and around HPF, followed by homogeneous refinement. This separated hibernating 70S ribosomes bound to E-site tRNA and HPF (46,684 particles, 2.81 Å) from vacant-type 70S ribosomes bound to E-site tRNA (444,131 particles, 2.70 Å) and translating-type 70S ribosomes bound to E- and P-site tRNAs (19,576 particles, 3.03 Å). Hibernating ribosomes were further separated by 3D variability analysis and homogeneous refinement into non-rotated and rotated states, and by heterogeneous refinement into 70S monomers (41,350 particles, 2.89 Å) and 100S dimers (5,334 particles, 4.52 Å). Grey labels indicate cryoSPARC project and job numbers.

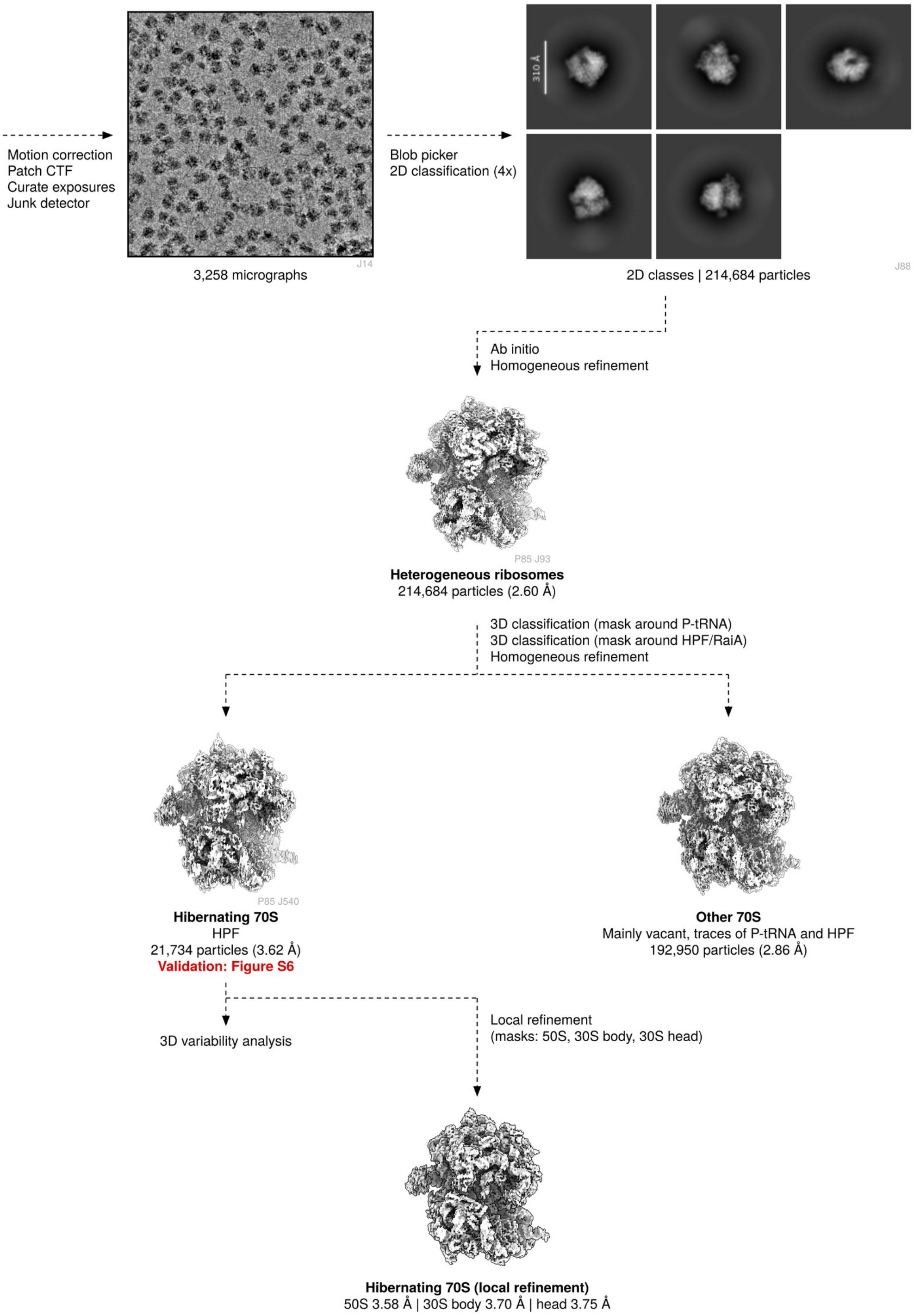


**Figure S2 | Cryo-EM data processing outline for *R. pickettii* ribosomes.** Micrographs (n = 3,258) were processed as in Figure S1. After ab initio reconstruction and homogeneous refinement (214,684 particles, 2.60 Å), 3D classification separated hibernating 70S ribosomes bound to HPF (21,734 particles, 3.62 Å) from other 70S ribosomes, mainly vacant, with traces of P-site tRNA and HPF (192,950 particles, 2.86 Å). Hibernating ribosomes were further analysed by 3D variability analysis and by local refinement with masks around the 50S subunit, the 30S body and the 30S head (3.58, 3.70 and 3.75 Å, respectively).

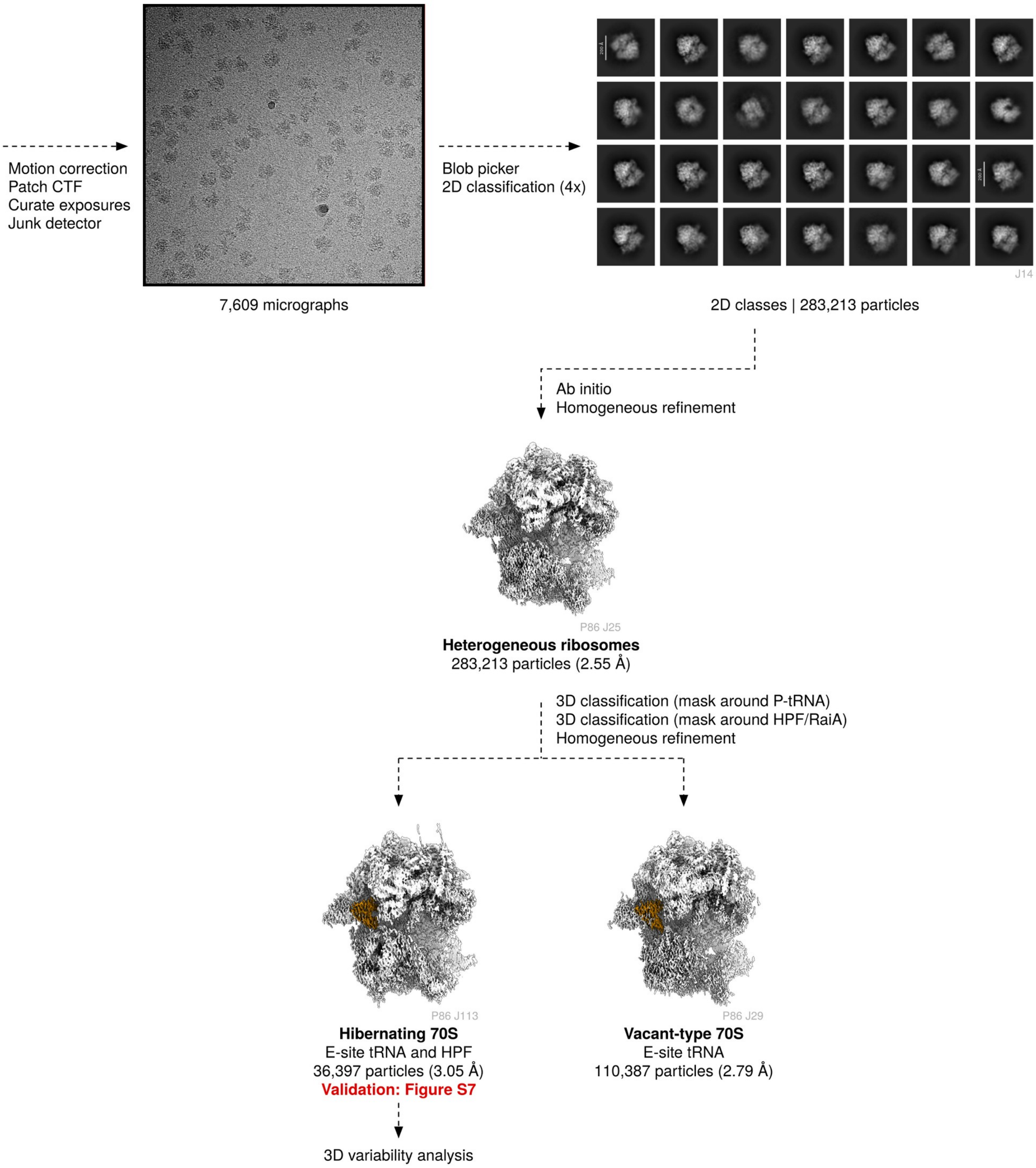


**Figure S3 | Cryo-EM data processing outline for *A. baumannii* ribosomes.** Micrographs (n = 7,609) were processed as in Figure S1. After ab initio reconstruction and homogeneous refinement (283,213 particles, 2.55 Å), 3D classification separated 70S ribosomes bound to E-site tRNA and HPF (36,397 particles, 3.05 Å) from 70S ribosomes bound to E-site tRNA alone (110,387 particles, 2.79 Å).

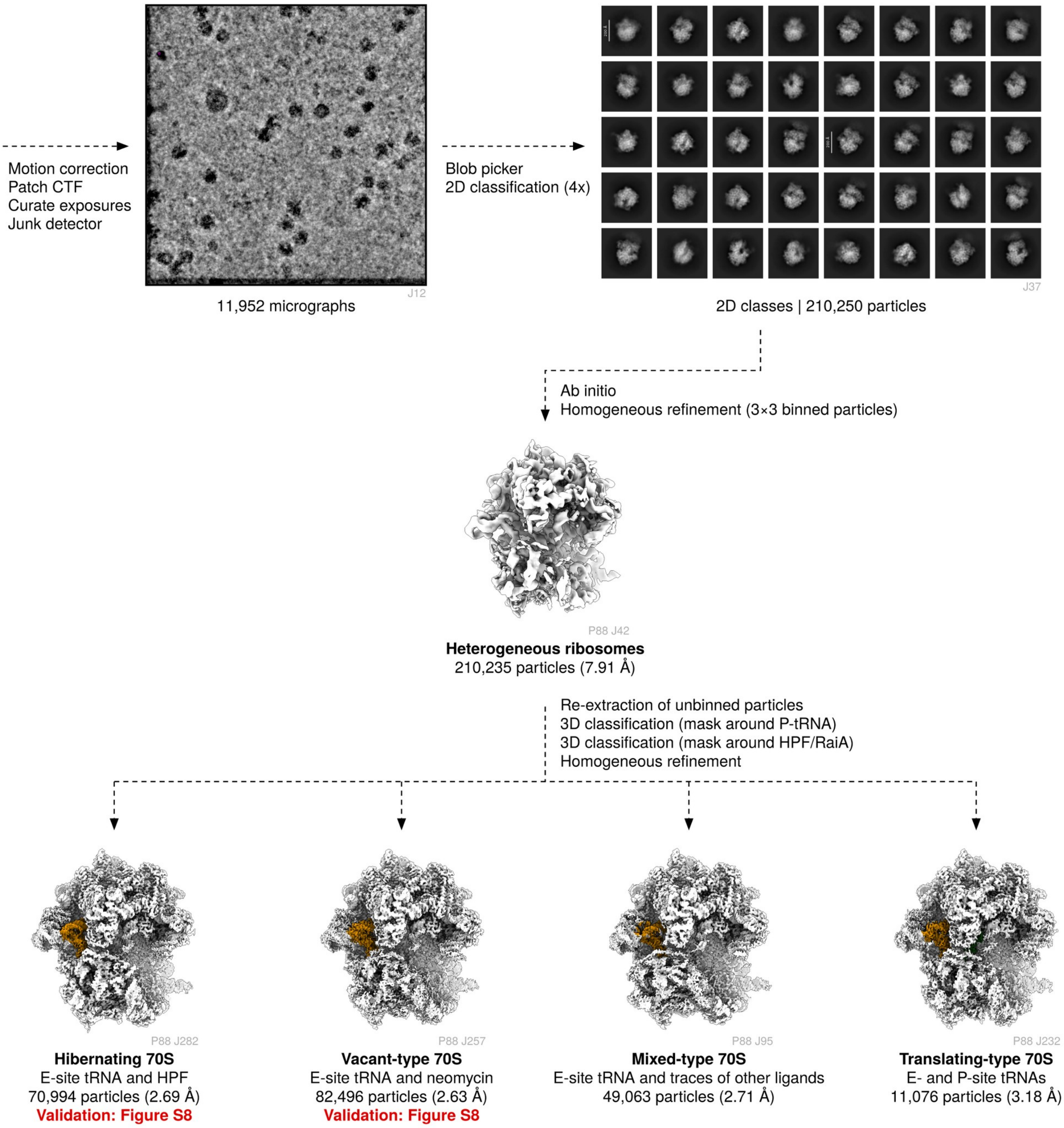



**Figure S4 | Cryo-EM data processing outline for *E. coli* ribosomes, neomycin-treated.** Micrographs (n = 11,952) were processed as in Figure S1. After ab initio reconstruction and homogeneous refinement of 3×3 binned particles (210,235 particles, 7.91 Å), particles were re-extracted without binning, and 3D classification separated hibernating 70S ribosomes bound to E-site tRNA and HPF (70,994 particles, 2.69 Å), vacant-type 70S ribosomes bound to E-site tRNA and neomycin (82,496 particles, 2.63 Å), mixed-type 70S ribosomes bound to E-site tRNA with traces of other ligands (49,063 particles, 2.71 Å) and translating-type 70S ribosomes bound to E- and P-site tRNAs (11,076 particles, 3.18 Å).

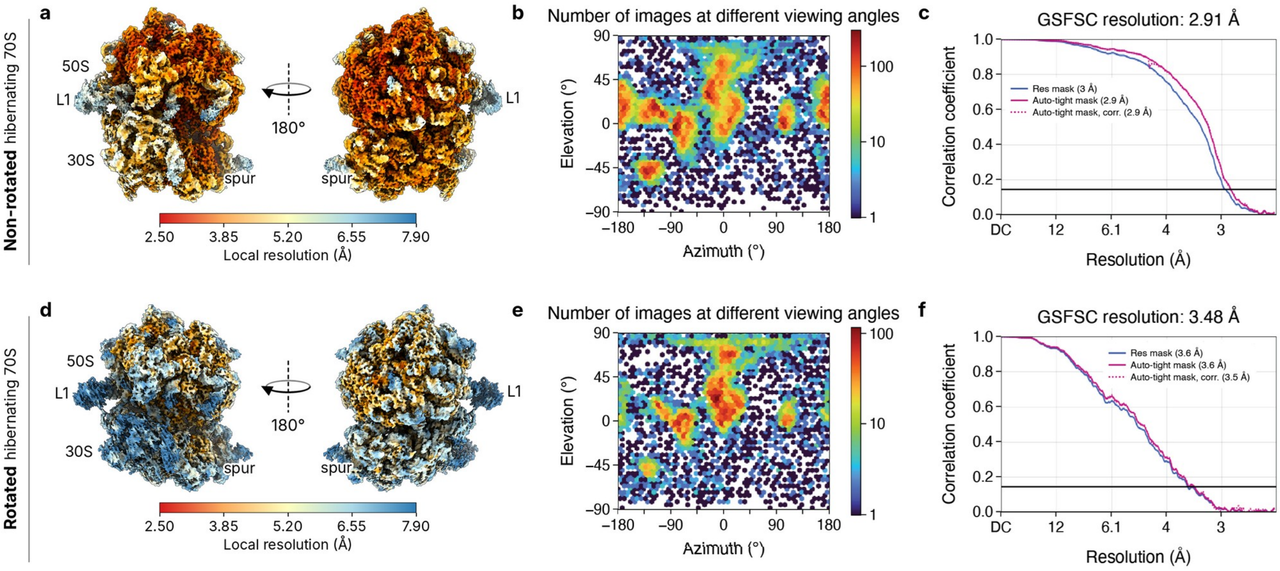



**Figure S5 | Validation of the cryo-EM maps of non-rotated and rotated 70S ribosomes bound to E-site tRNA and HPF or RaiA (a mixture of two proteins) from *E. coli*.** **a–c**, Non-rotated state; **d–f**, rotated state. **a**, **d**, Cryo-EM maps coloured by local resolution, shown in two views. **b**, **e**, Distribution of particle viewing directions. **c**, **f**, Gold-standard Fourier shell correlation (FSC) curves; the resolutions (2.91 Å and 3.48 Å) are estimated at FSC = 0.143.

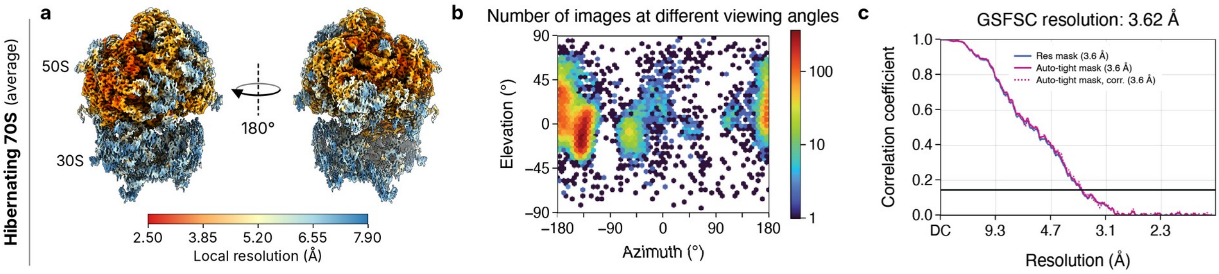



**Figure S6 | Validation of the cryo-EM map of HPF-bound 70S ribosomes from *R. pickettii*.** **a**, Cryo-EM map coloured by local resolution, shown in two views. **b**, Distribution of particle viewing directions. **c**, Gold-standard Fourier shell correlation (FSC) curves; the resolution (3.62 Å) is estimated at FSC = 0.143.

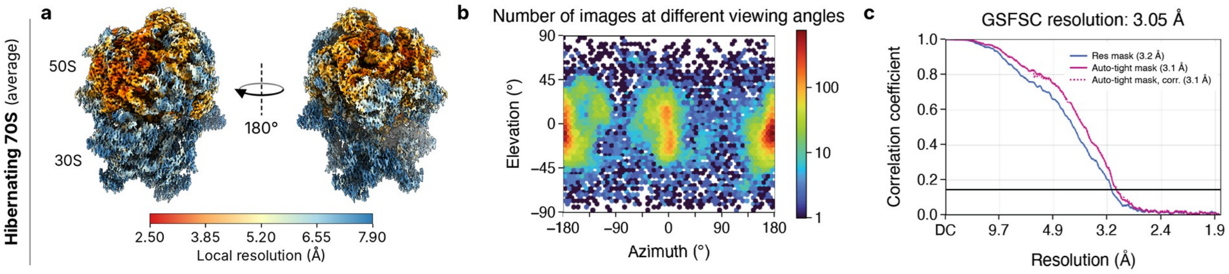



**Figure S7 | Validation of the cryo-EM map of HPF- and E-site-tRNA-bound 70S ribosomes from *A. baumannii*.** **a**, Cryo-EM map coloured by local resolution, shown in two views. **b**, Distribution of particle viewing directions. **c**, Gold-standard Fourier shell correlation (FSC) curves; the resolution (3.05 Å) is estimated at FSC = 0.143.

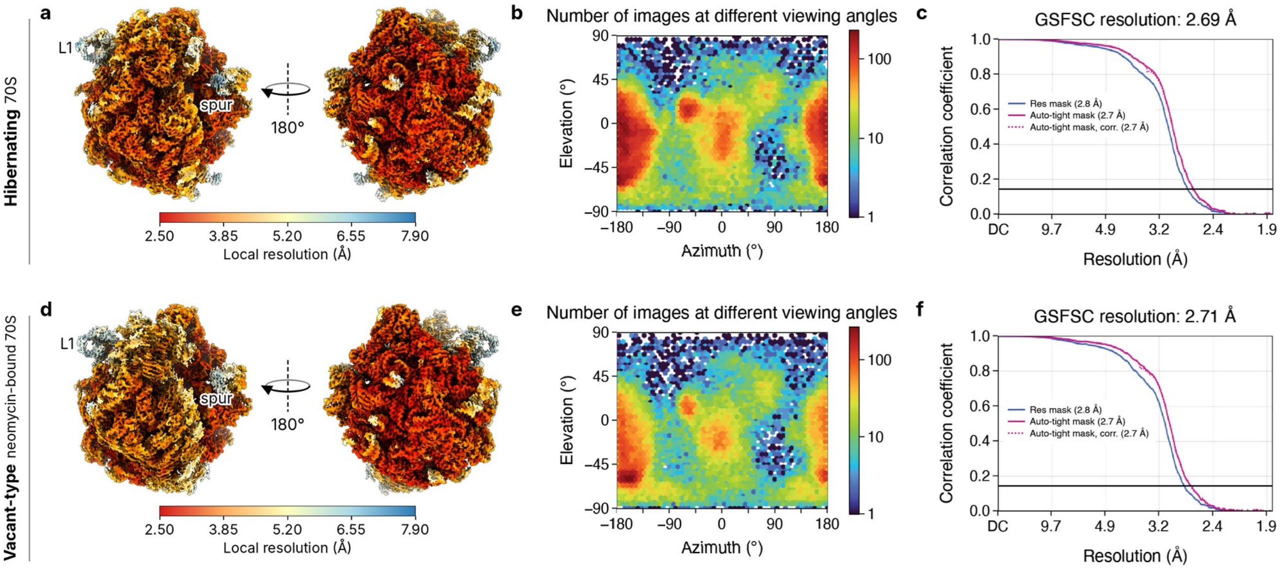



**Figure S8 | Validation of the cryo-EM maps of HPF/RaiA-bound or neomycin-bound 70S ribosomes with E-site tRNA from neomycin-treated *E. coli*.** **a–c**, hibernating-type 70S ribosomes bound to E-site tRNA and HPF/RaiA (mixture); **d–f**, vacant-type 70S ribosomes bound to E-site tRNA and neomycin. **a**, **d**, Cryo-EM maps coloured by local resolution, shown in two views. **b**, **e**, Distribution of particle viewing directions. **c**, **f**, Gold-standard Fourier shell correlation (FSC) curves; the resolutions (2.69 Å and 2.71 Å) are estimated at FSC = 0.143.

### E. coli 70S/HPF

Ecoli_70S-HPF_v9 (map J282, 2.69 Å)

Rainbow: N-terminus (blue) to C-terminus (red). Grey: cryo-EM density within 2.5 Å of the chain, contoured at half the median density at rRNA C4' atoms. Each chain is viewed face-on and scaled to fit, so sizes are not comparable.

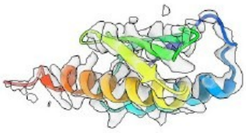

**HPF (chain x)**
residues 1–95, 95 modelled

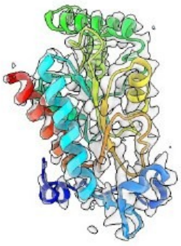

**uS2 (chain b)**
residues 4–227, 224 modelled

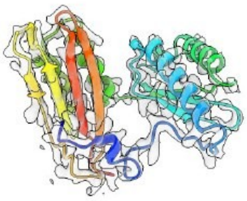

**uS3 (chain c)**
residues 1–206, 206 modelled

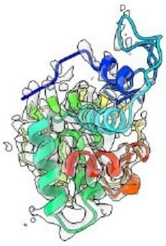

**uS4 (chain d)**
residues 1–205, 205 modelled

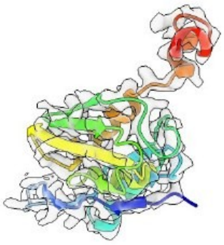

**uS5 (chain e)**
residues 9–165, 157 modelled

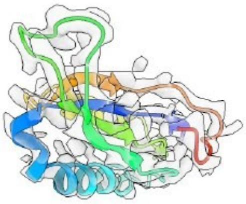

**bS6 (chain f)**
residues 1–100, 100 modelled

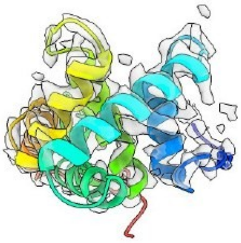

**uS7 (chain g)**
residues 1–161, 161 modelled

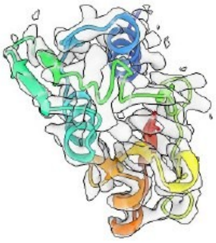

**uS8 (chain h)**
residues 1–129, 129 modelled

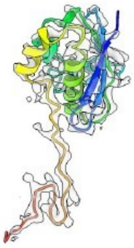

**uS9 (chain i)**
residues 3–129, 127 modelled

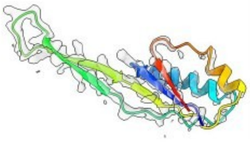

**uS10 (chain j)**
residues 5–102, 98 modelled

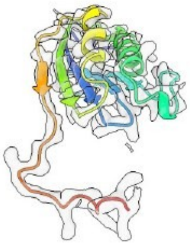

**uS11 (chain k)**
residues 12–127, 116 modelled

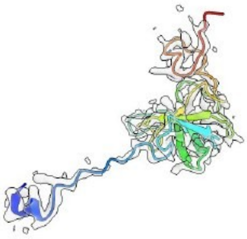

**uS12 (chain l)**
residues 1–123, 123 modelled

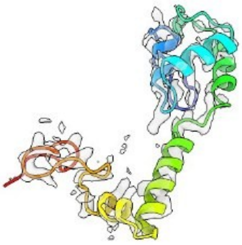

**uS13 (chain m)**
residues 1–114, 114 modelled

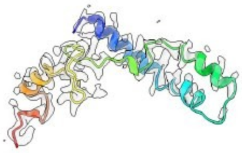

**uS14 (chain n)**
residues 1–101, 101 modelled

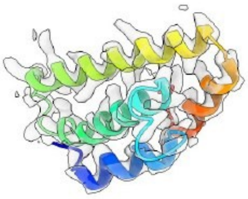

**uS15 (chain o)**
residues 1–88, 88 modelled

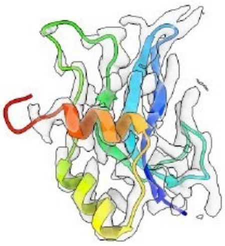

**bS16 (chain p)**
residues 1–82, 82 modelled

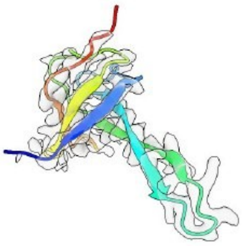

**uS17 (chain q)**
residues 3–82, 80 modelled

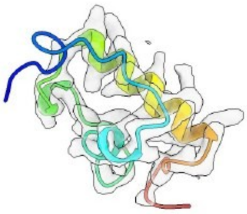

**bS18 (chain r)**
residues 9–73, 65 modelled

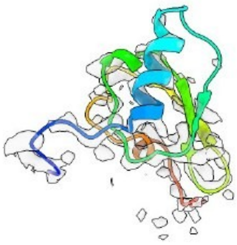

**uS19 (chain s)**
residues 2–80, 79 modelled

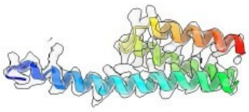

**bS20 (chain t)**
residues 2–86, 85 modelled

### E. coli 70S/HPF (continued)

Ecoli_70S-HPF_v9 (map J282, 2.69 Å)

Rainbow: N-terminus (blue) to C-terminus (red). Grey: cryo-EM density within 2.5 Å of the chain, contoured at half the median density at rRNA C4' atoms. Each chain is viewed face-on and scaled to fit, so sizes are not comparable.

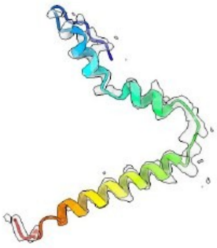

**bS21 (chain u)**
residues 3–67, 65 modelled

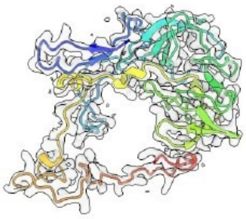

**uL2 (chain C)**
residues 1–271, 271 modelled

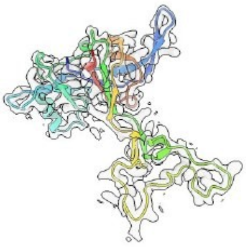

**uL3 (chain D)**
residues 1–209, 209 modelled

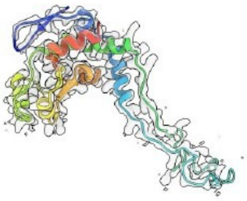

**uL4 (chain E)**
residues 1–201, 201 modelled

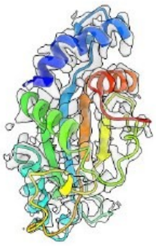

**uL5 (chain F)**
residues 1–177, 177 modelled

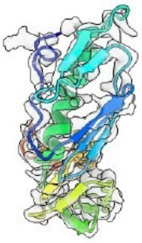

**uL6 (chain G)**
residues 1–176, 176 modelled

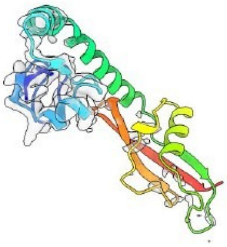

**bL9 (chain H)**
residues 1–149, 149 modelled

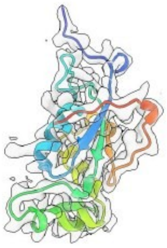

**uL13 (chain J)**
residues 1–142, 142 modelled

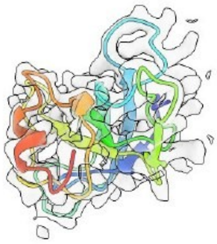

**uL14 (chain K)**
residues 1–122, 122 modelled

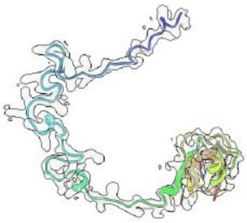

**uL15 (chain L)**
residues 2–144, 143 modelled

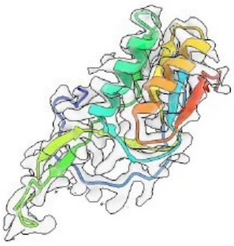

**uL16 (chain M)**
residues 1–136, 136 modelled

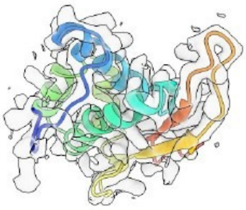

**bL17 (chain N)**
residues 1–120, 120 modelled

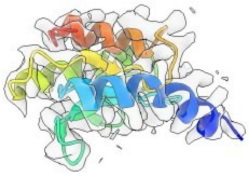

**uL18 (chain O)**
residues 2–117, 116 modelled

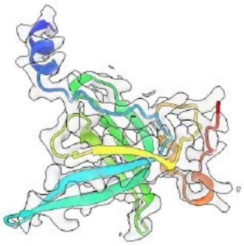

**bL19 (chain P)**
residues 1–114, 114 modelled

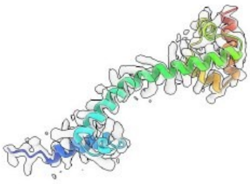

**bL20 (chain Q)**
residues 1–117, 117 modelled

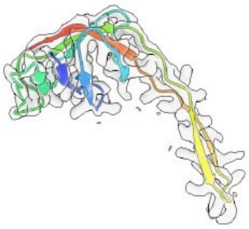

**bL21 (chain R)**
residues 1–103, 103 modelled

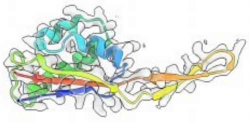

**uL22 (chain S)**
residues 1–110, 110 modelled

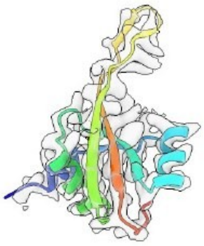

**uL23 (chain T)**
residues 1–93, 93 modelled

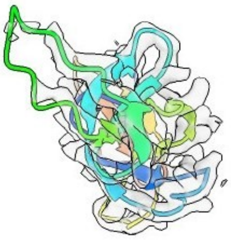

**uL24 (chain U)**
residues 1–102, 102 modelled

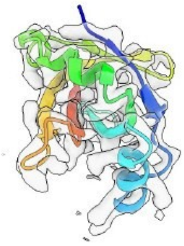

**bL25 (chain V)**
residues 1–94, 94 modelled

### E. coli 70S/HPF (continued)

Ecoli_70S-HPF_v9 (map J282, 2.69 Å)

Rainbow: N-terminus (blue) to C-terminus (red). Grey: cryo-EM density within 2.5 Å of the chain, contoured at half the median density at rRNA C4' atoms. Each chain is viewed face-on and scaled to fit, so sizes are not comparable.

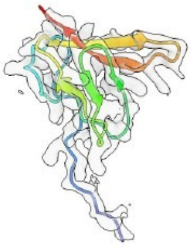

**bL27 (chain W)**
residues 7–81, 75 modelled

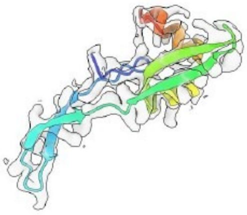

**bL28 (chain X)**
residues 1–77, 77 modelled

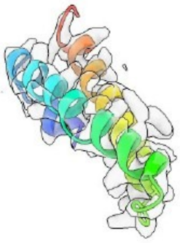

**uL29 (chain Y)**
residues 1–63, 63 modelled

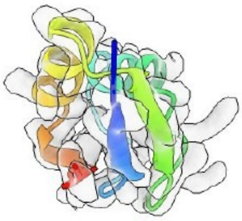

**uL30 (chain Z)**
residues 1–58, 58 modelled

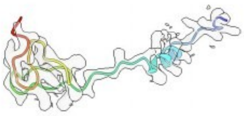

**bL32 (chain 0)**
residues 1–56, 56 modelled

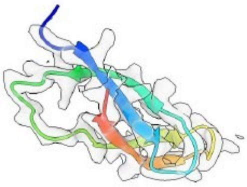

**bL33 (chain 1)**
residues 3–52, 50 modelled

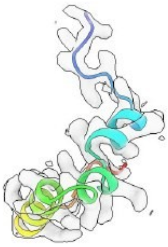

**bL34 (chain 2)**
residues 1–46, 46 modelled

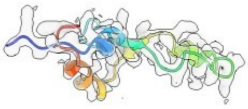

**bL35 (chain 3)**
residues 1–64, 64 modelled

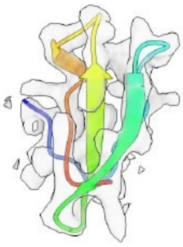

**bL36 (chain 4)**
residues 1–38, 38 modelled

### E. coli 70S/neomycin

Ecoli_70S-neomycin_v7 (map J95, 2.71 Å)

Rainbow: N-terminus (blue) to C-terminus (red). Grey: cryo-EM density within 2.5 Å of the chain, contoured at half the median density at rRNA C4' atoms. Each chain is viewed face-on and scaled to fit, so sizes are not comparable.

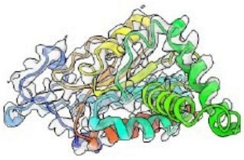

**uS2 (chain AB)**
residues 8–225, 218 modelled

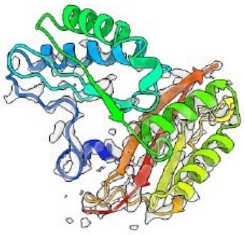

**uS3 (chain AC)**
residues 1–206, 206 modelled

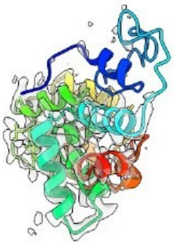

**uS4 (chain AD)**
residues 1–205, 205 modelled

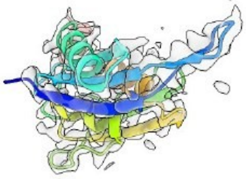

**uS5 (chain AE)**
residues 9–158, 150 modelled

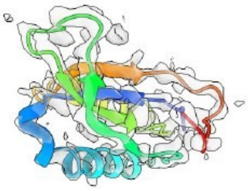

**bS6 (chain AF)**
residues 1–100, 100 modelled

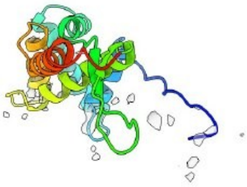

**uS7 (chain AG)**
residues 2–151, 150 modelled

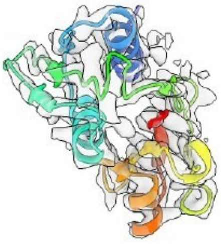

**uS8 (chain AH)**
residues 1–129, 129 modelled

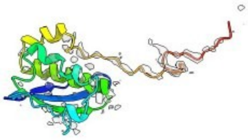

**uS9 (chain AI)**
residues 3–129, 127 modelled

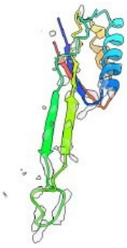

**uS10 (chain AJ)**
residues 5–102, 98 modelled

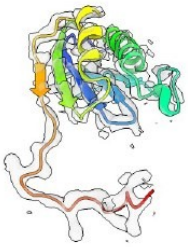

**uS11 (chain AK)**
residues 12–128, 117 modelled

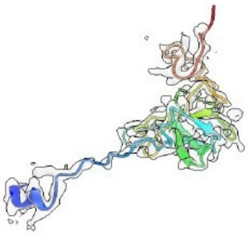

**uS12 (chain AL)**
residues 1–123, 123 modelled

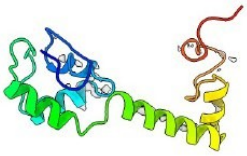

**uS13 (chain AM)**
residues 1–114, 114 modelled

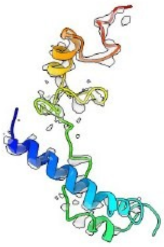

**uS14 (chain AN)**
residues 1–100, 96 modelled

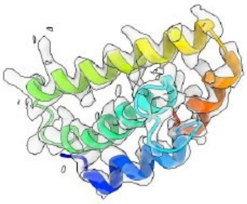

**uS15 (chain AO)**
residues 2–89, 88 modelled

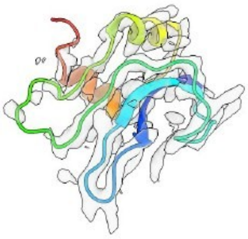

**bS16 (chain AP)**
residues 1–82, 82 modelled

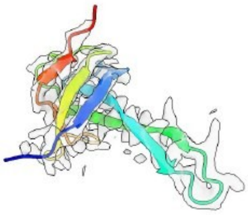

**uS17 (chain AQ)**
residues 3–82, 80 modelled

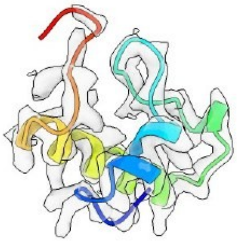

**bS18 (chain AR)**
residues 19–73, 55 modelled

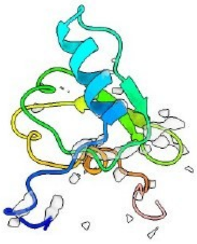

**uS19 (chain AS)**
residues 2–85, 84 modelled

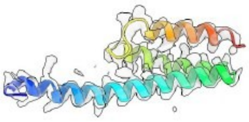

**bS20 (chain AT)**
residues 2–86, 85 modelled

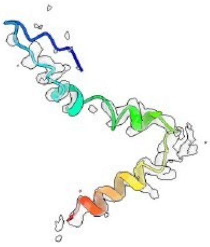

**bS21 (chain AU)**
residues 3–53, 51 modelled

### E. coli 70S/neomycin (continued)

Ecoli_70S-neomycin_v7 (map J95, 2.71 Å)

Rainbow: N-terminus (blue) to C-terminus (red). Grey: cryo-EM density within 2.5 Å of the chain, contoured at half the median density at rRNA C4' atoms. Each chain is viewed face-on and scaled to fit, so sizes are not comparable.

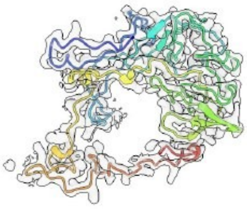

**uL2 (chain BC)**
residues 1–271, 271 modelled

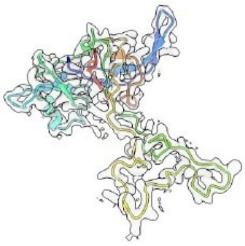

**uL3 (chain BD)**
residues 1–209, 209 modelled

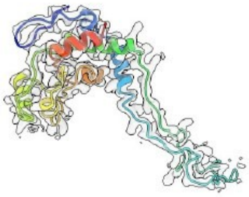

**uL4 (chain BE)**
residues 1–201, 201 modelled

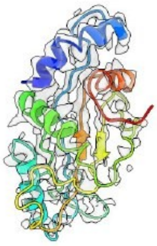

**uL5 (chain BF)**
residues 1–178, 178 modelled

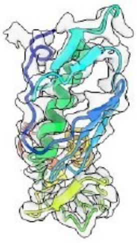

**uL6 (chain BG)**
residues 1–176, 176 modelled

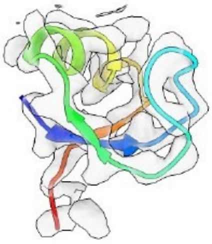

**bL9 (chain BH)**
residues 1–41, 41 modelled

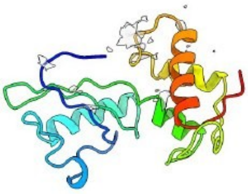

**uL11 (chain BI)**
residues 1–141, 141 modelled

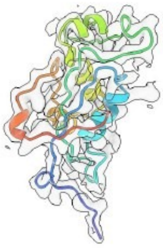

**uL13 (chain BJ)**
residues 1–142, 142 modelled

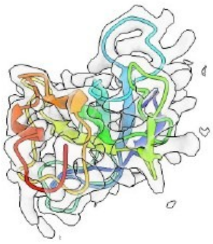

**uL14 (chain BK)**
residues 2–122, 121 modelled

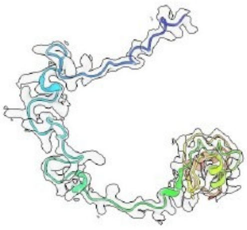

**uL15 (chain BL)**
residues 2–144, 143 modelled

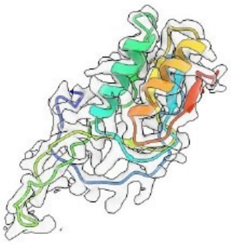

**uL16 (chain BM)**
residues 1–136, 136 modelled

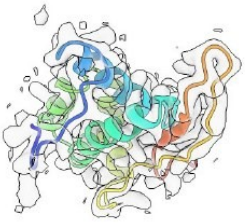

**bL17 (chain BN)**
residues 1–120, 120 modelled

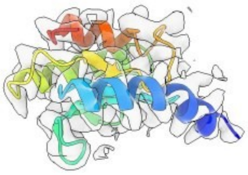

**uL18 (chain BO)**
residues 2–117, 116 modelled

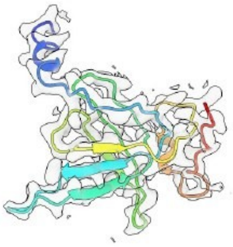

**bL19 (chain BP)**
residues 1–114, 114 modelled

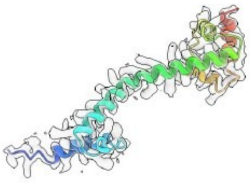

**bL20 (chain BQ)**
residues 1–117, 117 modelled

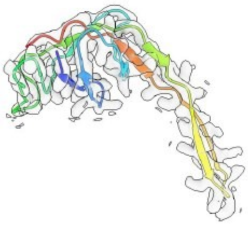

**bL21 (chain BR)**
residues 1–103, 103 modelled

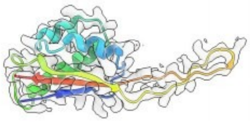

**uL22 (chain BS)**
residues 1–110, 110 modelled

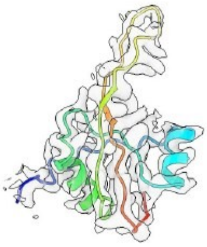

**uL23 (chain BT)**
residues 1–93, 93 modelled

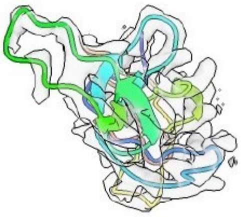

**uL24 (chain BU)**
residues 1–102, 102 modelled

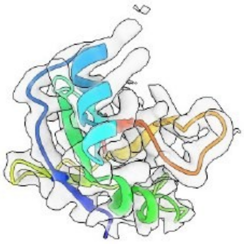

**bL25 (chain BV)**
residues 1–94, 94 modelled

### E. coli 70S/neomycin (continued)

Ecoli_70S-neomycin_v7 (map J95, 2.71 Å)

Rainbow: N-terminus (blue) to C-terminus (red). Grey: cryo-EM density within 2.5 Å of the chain, contoured at half the median density at rRNA C4' atoms. Each chain is viewed face-on and scaled to fit, so sizes are not comparable.

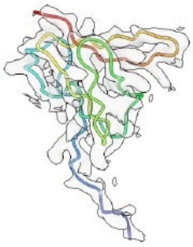

**bL27 (chain BW)**
residues 6–84, 79 modelled

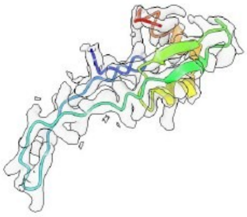

**bL28 (chain BZ)**
residues 2–78, 77 modelled

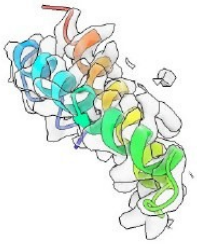

**uL29 (chain BX)**
residues 1–63, 63 modelled

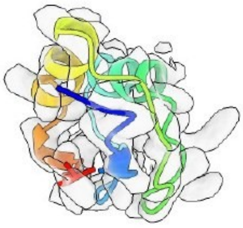

**uL30 (chain BY)**
residues 1–58, 58 modelled

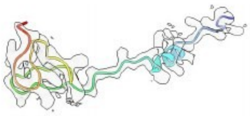

**bL32 (chain B0)**
residues 1–56, 56 modelled

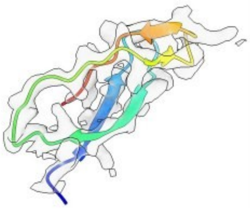

**bL33 (chain B1)**
residues 3–52, 50 modelled

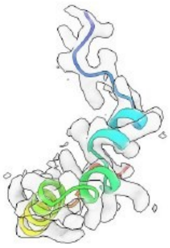

**bL34 (chain B2)**
residues 1–46, 46 modelled

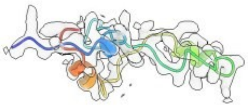

**bL35 (chain B3)**
residues 1–64, 64 modelled

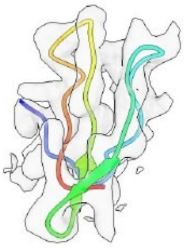

**bL36 (chain B4)**
residues 1–38, 38 modelled

### E. coli 70S non-rotated

Ecoli_70S_non-rotated_v9b (map J250, 2.91 Å)

Rainbow: N-terminus (blue) to C-terminus (red). Grey: cryo-EM density within 2.5 Å of the chain, contoured at half the median density at rRNA C4' atoms. Each chain is viewed face-on and scaled to fit, so sizes are not comparable.

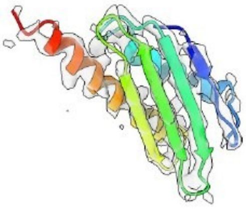

**HPF (chain x)**
residues 1–95, 95 modelled

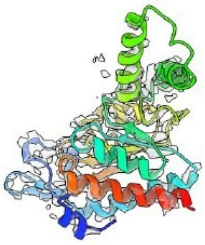

**uS2 (chain b)**
residues 4–227, 224 modelled

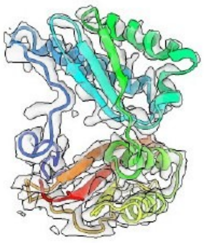

**uS3 (chain c)**
residues 1–206, 206 modelled

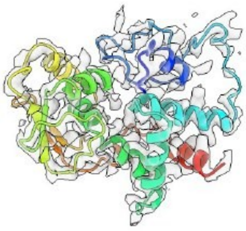

**uS4 (chain d)**
residues 1–205, 205 modelled

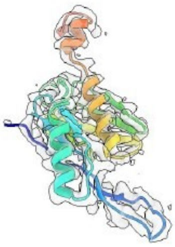

**uS5 (chain e)**
residues 9–165, 157 modelled

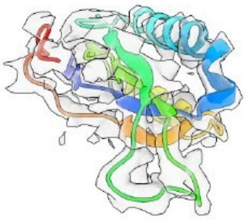

**bS6 (chain f)**
residues 1–100, 100 modelled

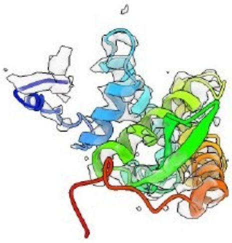

**uS7 (chain g)**
residues 1–161, 161 modelled

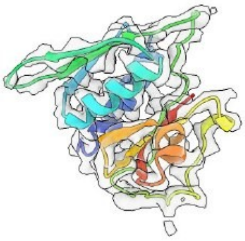

**uS8 (chain h)**
residues 1–129, 129 modelled

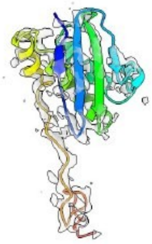

**uS9 (chain i)**
residues 3–129, 127 modelled

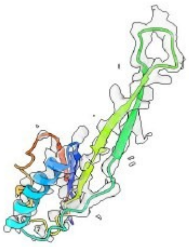

**uS10 (chain j)**
residues 5–102, 98 modelled

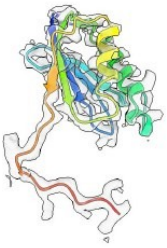

**uS11 (chain k)**
residues 12–127, 116 modelled

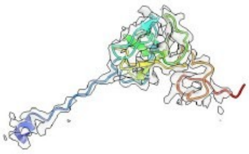

**uS12 (chain l)**
residues 1–123, 123 modelled

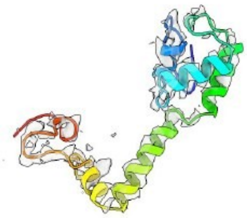

**uS13 (chain m)**
residues 1–114, 114 modelled

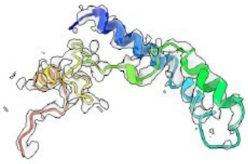

**uS14 (chain n)**
residues 1–101, 101 modelled

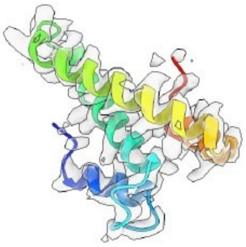

**uS15 (chain o)**
residues 1–88, 88 modelled

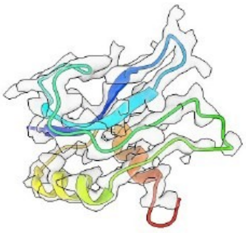

**bS16 (chain p)**
residues 1–82, 82 modelled

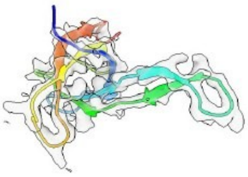

**uS17 (chain q)**
residues 3–82, 80 modelled

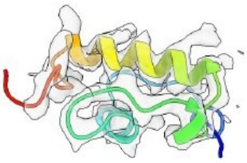

**bS18 (chain r)**
residues 9–73, 65 modelled

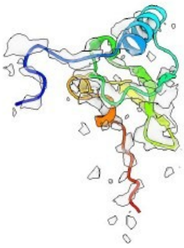

**uS19 (chain s)**
residues 2–80, 79 modelled

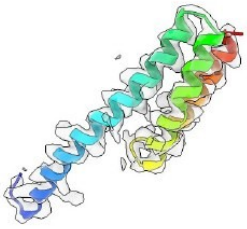

**bS20 (chain t)**
residues 2–86, 85 modelled

### E. coli 70S non-rotated (continued)

Ecoli_70S_non-rotated_v9b (map J250, 2.91 Å)

Rainbow: N-terminus (blue) to C-terminus (red). Grey: cryo-EM density within 2.5 Å of the chain, contoured at half the median density at rRNA C4' atoms. Each chain is viewed face-on and scaled to fit, so sizes are not comparable.

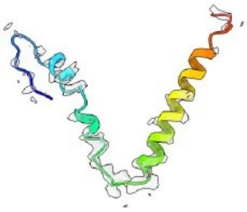

**bS21 (chain u)**
residues 3–67, 65 modelled

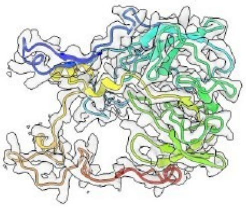

**uL2 (chain C)**
residues 1–271, 271 modelled

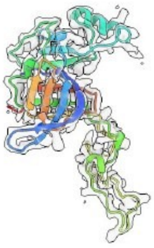

**uL3 (chain D)**
residues 1–209, 209 modelled

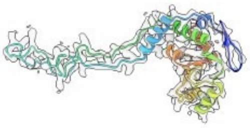

**uL4 (chain E)**
residues 1–201, 201 modelled

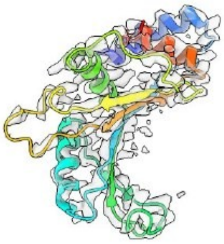

**uL5 (chain F)**
residues 1–177, 177 modelled

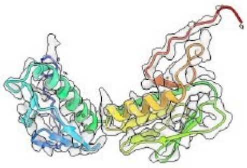

**uL6 (chain G)**
residues 1–176, 176 modelled

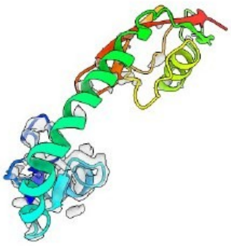

**bL9 (chain H)**
residues 1–149, 149 modelled

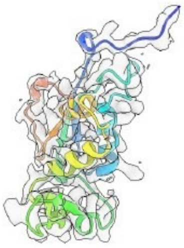

**uL13 (chain J)**
residues 1–142, 142 modelled

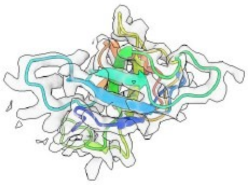

**uL14 (chain K)**
residues 1–122, 122 modelled

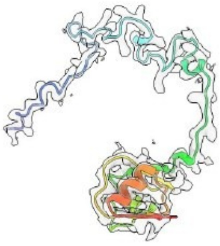

**uL15 (chain L)**
residues 2–144, 143 modelled

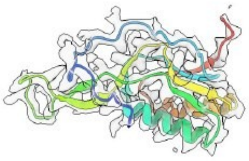

**uL16 (chain M)**
residues 1–136, 136 modelled

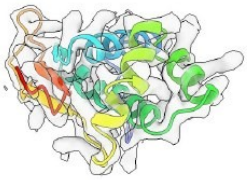

**bL17 (chain N)**
residues 1–120, 120 modelled

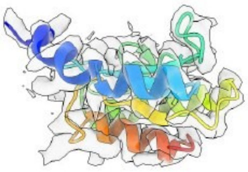

**uL18 (chain O)**
residues 2–117, 116 modelled

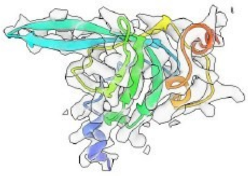

**bL19 (chain P)**
residues 1–114, 114 modelled

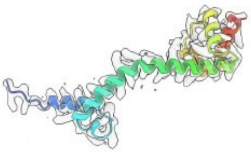

**bL20 (chain Q)**
residues 1–117, 117 modelled

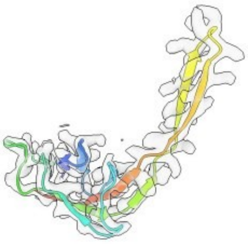

**bL21 (chain R)**
residues 1–103, 103 modelled

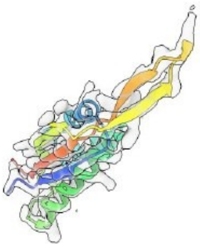

**uL22 (chain S)**
residues 1–110, 110 modelled

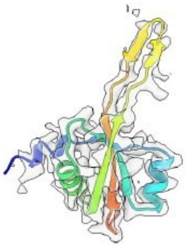

**uL23 (chain T)**
residues 1–93, 93 modelled

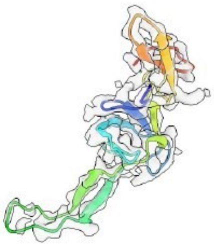

**uL24 (chain U)**
residues 1–102, 102 modelled

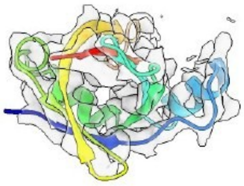

**bL25 (chain V)**
residues 1–94, 94 modelled

### E. coli 70S non-rotated (continued)

Ecoli_70S_non-rotated_v9b (map J250, 2.91 Å)

Rainbow: N-terminus (blue) to C-terminus (red). Grey: cryo-EM density within 2.5 Å of the chain, contoured at half the median density at rRNA C4' atoms. Each chain is viewed face-on and scaled to fit, so sizes are not comparable.

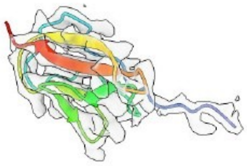

**bL27 (chain W)**
residues 7–81, 75 modelled

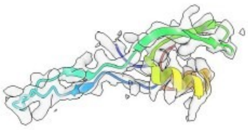

**bL28 (chain X)**
residues 1–77, 77 modelled

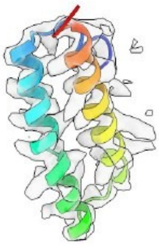

**uL29 (chain Y)**
residues 1–63, 63 modelled

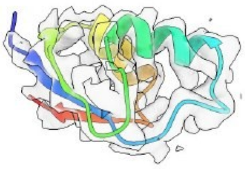

**uL30 (chain Z)**
residues 1–58, 58 modelled

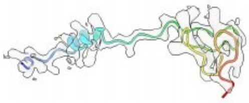

**bL32 (chain 0)**
residues 1–56, 56 modelled

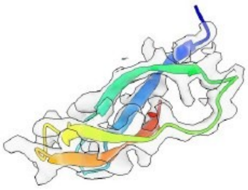

**bL33 (chain 1)**
residues 3–52, 50 modelled

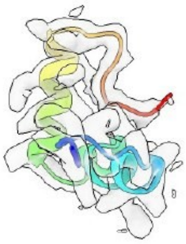

**bL34 (chain 2)**
residues 1–46, 46 modelled

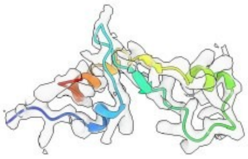

**bL35 (chain 3)**
residues 1–64, 64 modelled

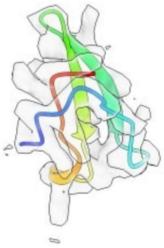

**bL36 (chain 4)**
residues 1–38, 38 modelled

### E. coli 70S rotated

Ecoli_70S_rotated_v9 (map J251, 3.48 Å)

Rainbow: N-terminus (blue) to C-terminus (red). Grey: cryo-EM density within 2.5 Å of the chain, contoured at half the median density at rRNA C4' atoms. Each chain is viewed face-on and scaled to fit, so sizes are not comparable.

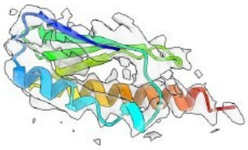

**HPF (chain x)**
residues 2–95, 94 modelled

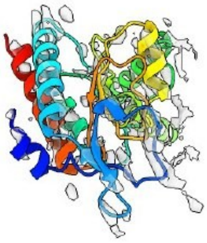

**uS2 (chain b)**
residues 4–227, 224 modelled

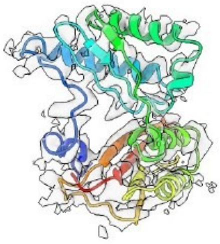

**uS3 (chain c)**
residues 1–206, 206 modelled

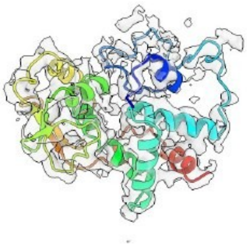

**uS4 (chain d)**
residues 1–205, 205 modelled

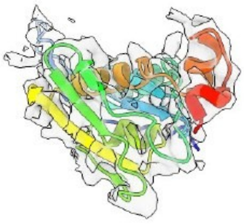

**uS5 (chain e)**
residues 9–165, 157 modelled

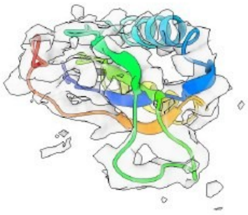

**bS6 (chain f)**
residues 1–100, 100 modelled

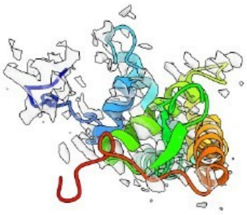

**uS7 (chain g)**
residues 1–161, 161 modelled

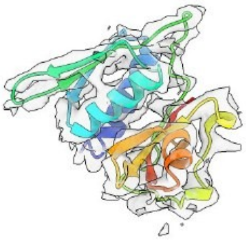

**uS8 (chain h)**
residues 1–129, 129 modelled

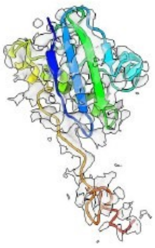

**uS9 (chain i)**
residues 3–129, 127 modelled

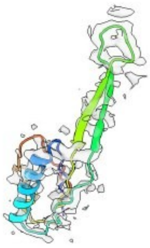

**uS10 (chain j)**
residues 5–102, 98 modelled

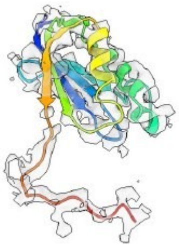

**uS11 (chain k)**
residues 12–127, 116 modelled

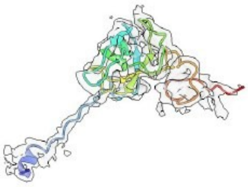

**uS12 (chain l)**
residues 1–123, 123 modelled

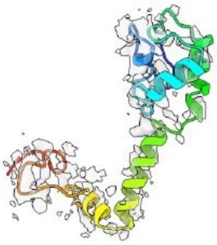

**uS13 (chain m)**
residues 1–114, 114 modelled

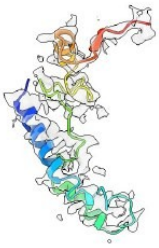

**uS14 (chain n)**
residues 1–101, 101 modelled

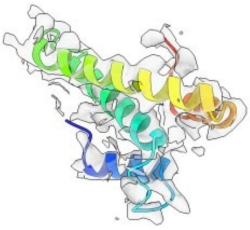

**uS15 (chain o)**
residues 1–88, 88 modelled

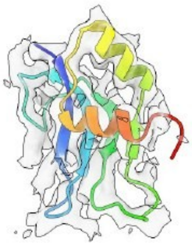

**bS16 (chain p)**
residues 1–82, 82 modelled

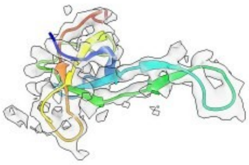

**uS17 (chain q)**
residues 3–82, 80 modelled

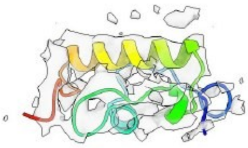

**bS18 (chain r)**
residues 9–73, 65 modelled

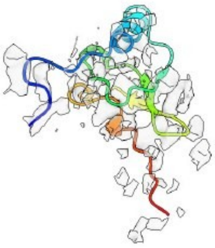

**uS19 (chain s)**
residues 2–80, 79 modelled

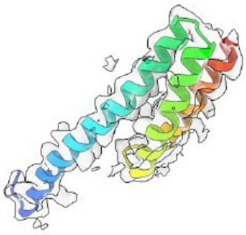

**bS20 (chain t)**
residues 2–86, 85 modelled

### E. coli 70S rotated (continued)

Ecoli_70S_rotated_v9 (map J251, 3.48 Å)

Rainbow: N-terminus (blue) to C-terminus (red). Grey: cryo-EM density within 2.5 Å of the chain, contoured at half the median density at rRNA C4' atoms. Each chain is viewed face-on and scaled to fit, so sizes are not comparable.

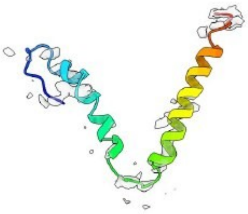

**bS21 (chain u)**
residues 3–67, 65 modelled

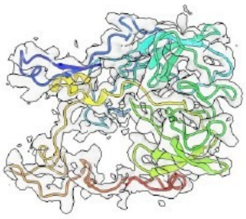

**uL2 (chain C)**
residues 1–271, 271 modelled

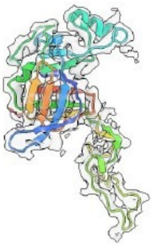

**uL3 (chain D)**
residues 1–209, 209 modelled

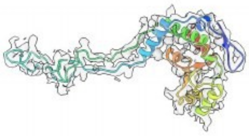

**uL4 (chain E)**
residues 1–201, 201 modelled

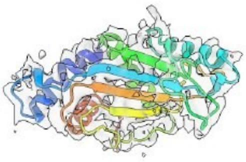

**uL5 (chain F)**
residues 1–177, 177 modelled

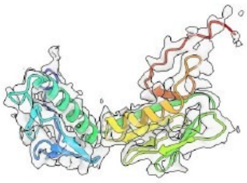

**uL6 (chain G)**
residues 1–176, 176 modelled

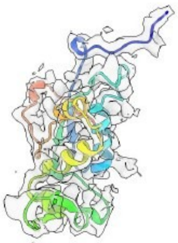

**uL13 (chain J)**
residues 1–142, 142 modelled

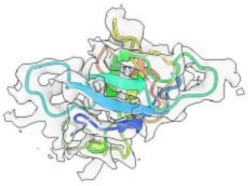

**uL14 (chain K)**
residues 1–122, 122 modelled

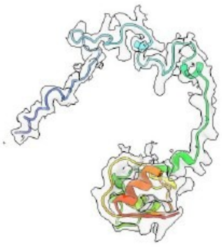

**uL15 (chain L)**
residues 2–144, 143 modelled

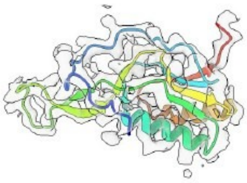

**uL16 (chain M)**
residues 1–136, 136 modelled

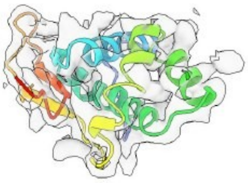

**bL17 (chain N)**
residues 1–120, 120 modelled

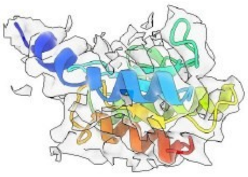

**uL18 (chain O)**
residues 2–117, 116 modelled

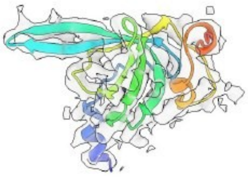

**bL19 (chain P)**
residues 1–114, 114 modelled

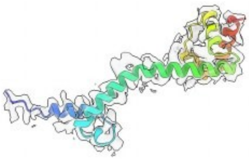

**bL20 (chain Q)**
residues 1–117, 117 modelled

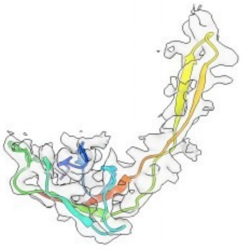

**bL21 (chain R)**
residues 1–103, 103 modelled

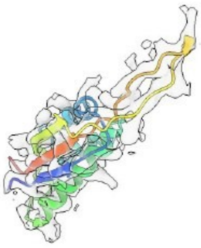

**uL22 (chain S)**
residues 1–110, 110 modelled

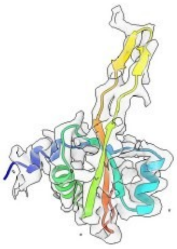

**uL23 (chain T)**
residues 1–93, 93 modelled

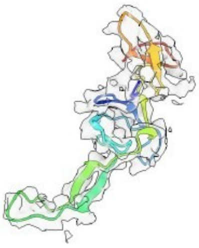

**uL24 (chain U)**
residues 1–102, 102 modelled

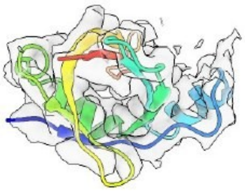

**bL25 (chain V)**
residues 1–94, 94 modelled

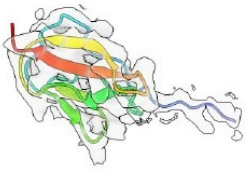

**bL27 (chain W)**
residues 7–81, 75 modelled

### E. coli 70S rotated (continued)

Ecoli_70S_rotated_v9 (map J251, 3.48 Å)

Rainbow: N-terminus (blue) to C-terminus (red). Grey: cryo-EM density within 2.5 Å of the chain, contoured at half the median density at rRNA C4' atoms. Each chain is viewed face-on and scaled to fit, so sizes are not comparable.

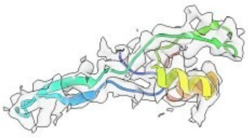

**bL28 (chain X)**
residues 1–77, 77 modelled

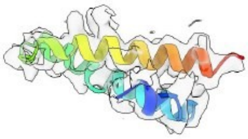

**uL29 (chain Y)**
residues 1–63, 63 modelled

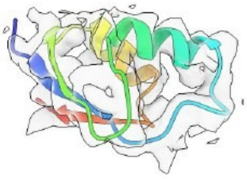

**uL30 (chain Z)**
residues 1–58, 58 modelled

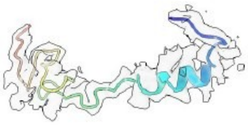

**bL32 (chain 0)**
residues 1–56, 56 modelled

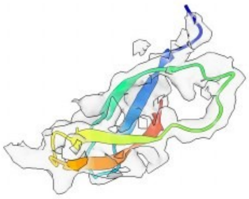

**bL33 (chain 1)**
residues 3–52, 50 modelled

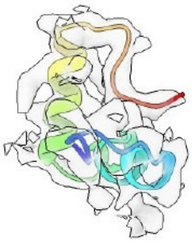

**bL34 (chain 2)**
residues 1–46, 46 modelled

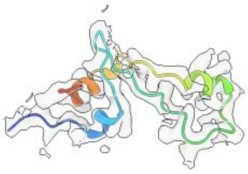

**bL35 (chain 3)**
residues 1–64, 64 modelled

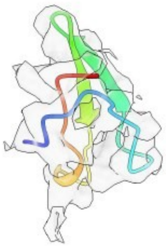

**bL36 (chain 4)**
residues 1–38, 38 modelled

### A. baumannii 30S/HPF

Abaumannii_30S-HPF_v8b (map J115, 3.05 Å)

Rainbow: N-terminus (blue) to C-terminus (red). Grey: cryo-EM density within 2.5 Å of the chain, contoured at half the median density at rRNA C4' atoms. Each chain is viewed face-on and scaled to fit, so sizes are not comparable.

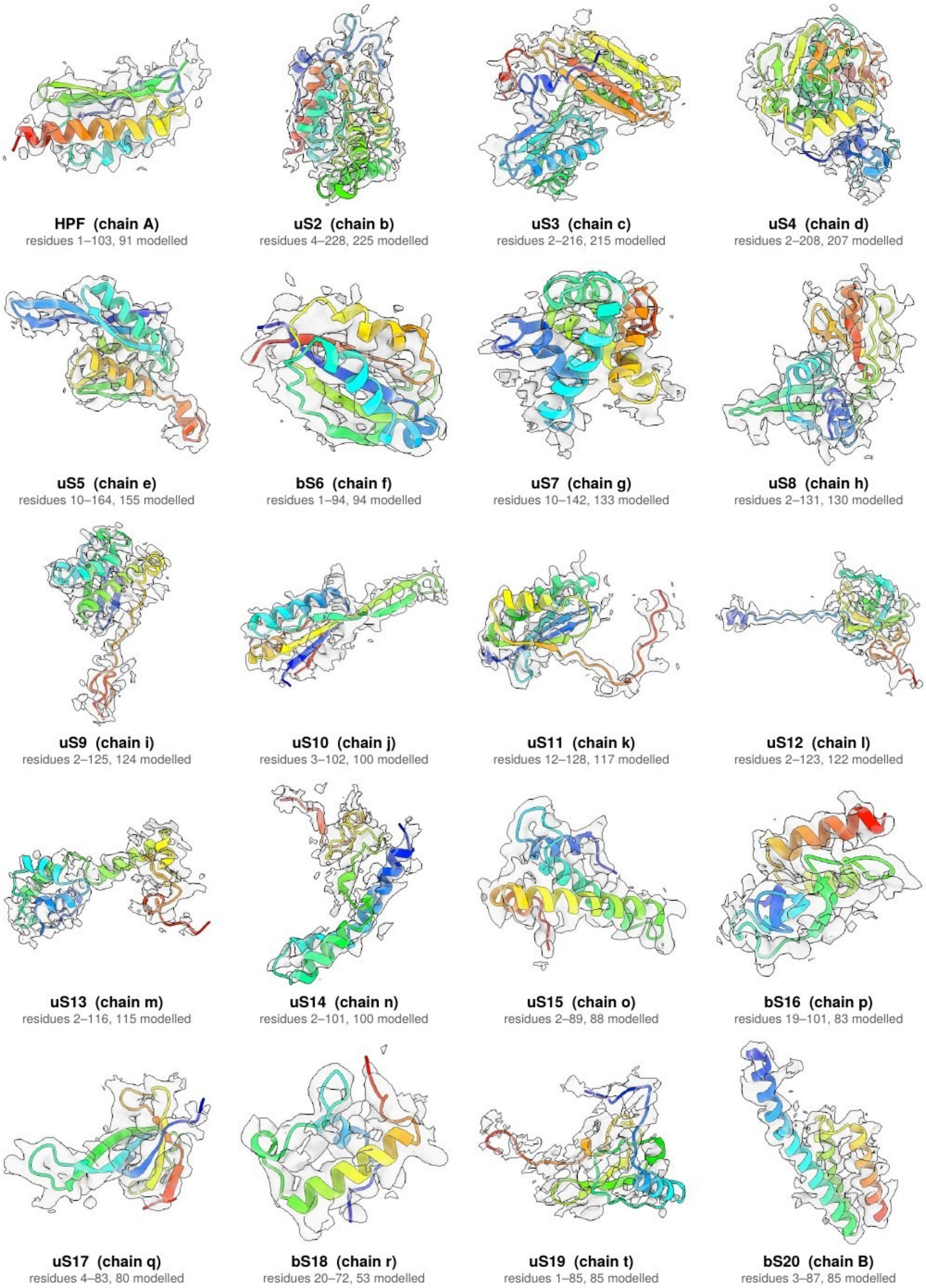

### A. baumannii 30S/HPF (continued)

Abaumannii_30S-HPF_v8b (map J115, 3.05 Å)

Rainbow: N-terminus (blue) to C-terminus (red). Grey: cryo-EM density within 2.5 Å of the chain, contoured at half the median density at rRNA C4' atoms. Each chain is viewed face-on and scaled to fit, so sizes are not comparable.

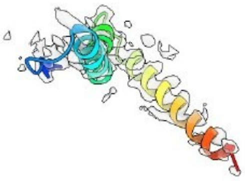

**bS21 (chain u)**
residues 1–66, 66 modelled

### A. baumannii 50S

Abaumannii_50S_v9 (map J113, 3.05 Å)

Rainbow: N-terminus (blue) to C-terminus (red). Grey: cryo-EM density within 2.5 Å of the chain, contoured at half the median density at rRNA C4' atoms. Each chain is viewed face-on and scaled to fit, so sizes are not comparable.

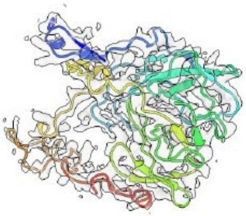

**uL2 (chain A)**
residues 2–273, 272 modelled

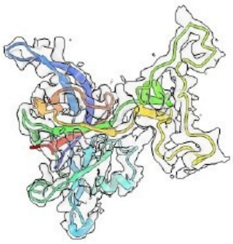

**uL3 (chain B)**
residues 2–212, 211 modelled

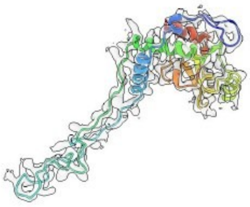

**uL4 (chain C)**
residues 2–200, 199 modelled

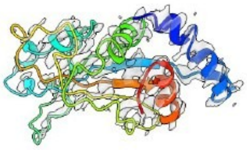

**uL5 (chain D)**
residues 2–177, 176 modelled

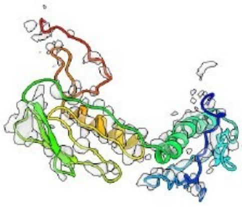

**uL6 (chain E)**
residues 2–176, 175 modelled

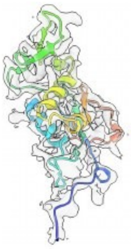

**uL13 (chain F)**
residues 1–142, 142 modelled

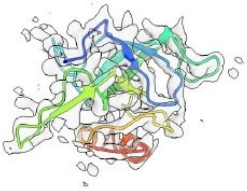

**uL14 (chain G)**
residues 1–122, 122 modelled

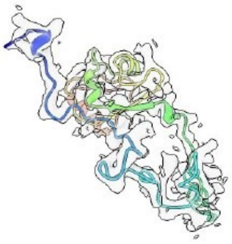

**uL15 (chain H)**
residues 2–145, 144 modelled

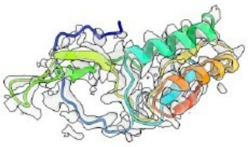

**uL16 (chain I)**
residues 1–137, 137 modelled

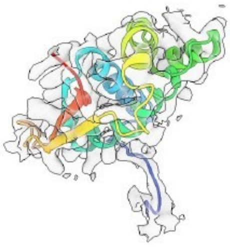

**bL17 (chain J)**
residues 1–119, 119 modelled

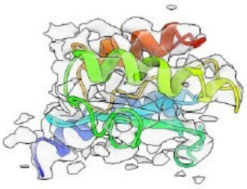

**uL18 (chain K)**
residues 2–116, 115 modelled

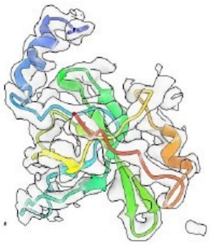

**bL19 (chain L)**
residues 2–118, 117 modelled

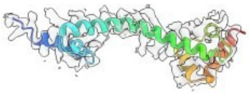

**bL20 (chain M)**
residues 2–118, 117 modelled

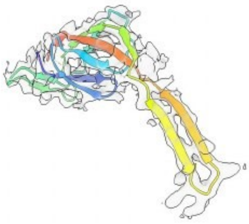

**bL21 (chain N)**
residues 1–103, 103 modelled

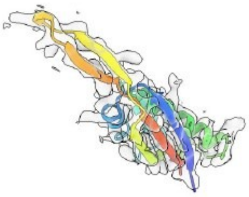

**uL22 (chain O)**
residues 2–110, 109 modelled

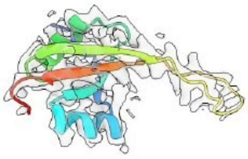

**uL23 (chain P)**
residues 3–90, 88 modelled

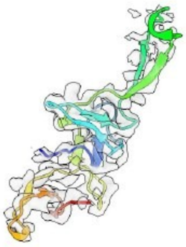

**uL24 (chain Q)**
residues 2–103, 102 modelled

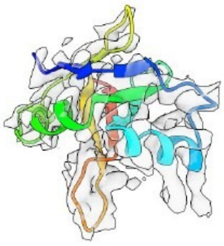

**bL25 (chain R)**
residues 3–98, 96 modelled

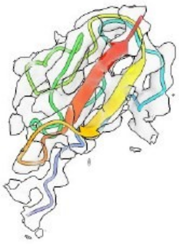

**bL27 (chain S)**
residues 12–84, 73 modelled

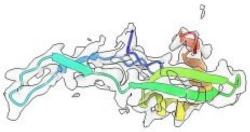

**bL28 (chain T)**
residues 2–78, 77 modelled

### A. baumannii 50S (continued)

Abaumannii_50S_v9 (map J113, 3.05 Å)

Rainbow: N-terminus (blue) to C-terminus (red). Grey: cryo-EM density within 2.5 Å of the chain, contoured at half the median density at rRNA C4' atoms. Each chain is viewed face-on and scaled to fit, so sizes are not comparable.

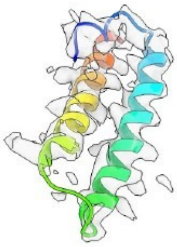

**uL29 (chain U)**
residues 2–62, 61 modelled

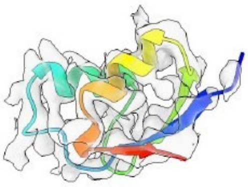

**uL30 (chain V)**
residues 1–57, 57 modelled

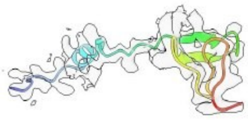

**bL32 (chain X)**
residues 2–55, 54 modelled

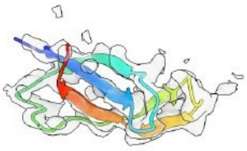

**bL33 (chain Y)**
residues 1–51, 51 modelled

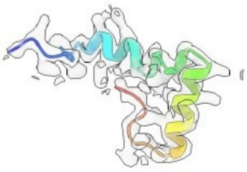

**bL34 (chain Z)**
residues 1–44, 44 modelled

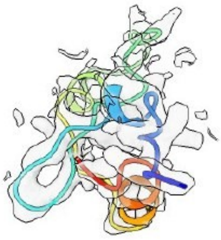

**bL35 (chain a)**
residues 2–64, 63 modelled

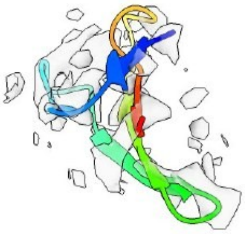

**bL36 (chain b)**
residues 1–38, 38 modelled

### R. pickettii K-288 70S/HPF

Rpickettii_70S-HPF_v8c (map J540, 3.62 Å)

Rainbow: N-terminus (blue) to C-terminus (red). Grey: cryo-EM density within 2.5 Å of the chain, contoured at half the median density at rRNA C4' atoms. Each chain is viewed face-on and scaled to fit, so sizes are not comparable.

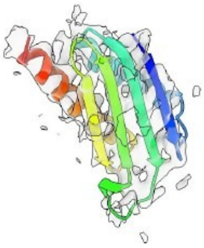

**HPF (chain x)**
residues 1–97, 97 modelled

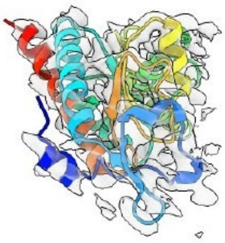

**uS2 (chain b)**
residues 2–229, 228 modelled

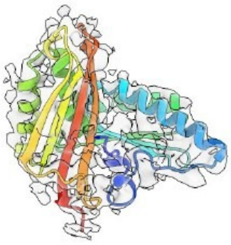

**uS3 (chain c)**
residues 2–208, 207 modelled

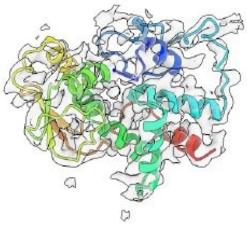

**uS4 (chain d)**
residues 1–207, 207 modelled

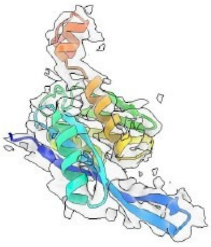

**uS5 (chain e)**
residues 15–172, 158 modelled

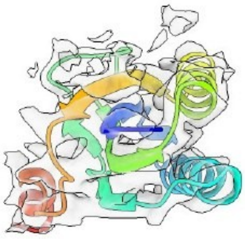

**bS6 (chain f)**
residues 1–108, 108 modelled

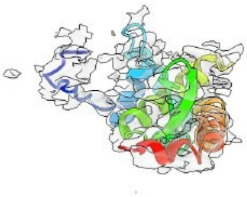

**uS7 (chain g)**
residues 1–156, 156 modelled

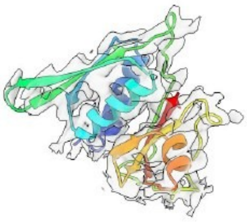

**uS8 (chain h)**
residues 2–131, 130 modelled

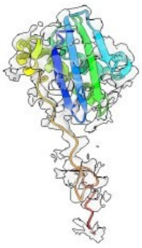

**uS9 (chain i)**
residues 3–130, 128 modelled

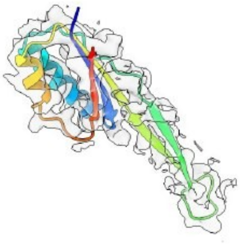

**uS10 (chain j)**
residues 3–103, 101 modelled

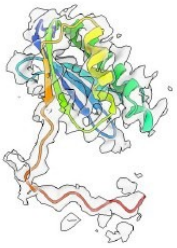

**uS11 (chain k)**
residues 16–133, 118 modelled

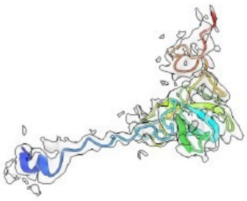

**uS12 (chain l)**
residues 1–125, 125 modelled

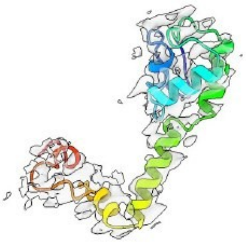

**uS13 (chain m)**
residues 1–113, 113 modelled

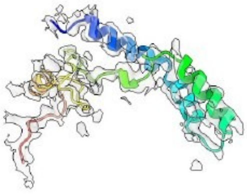

**uS14 (chain n)**
residues 1–101, 101 modelled

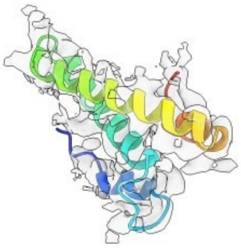

**uS15 (chain o)**
residues 3–89, 87 modelled

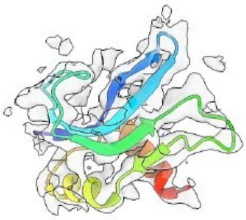

**bS16 (chain p)**
residues 1–81, 81 modelled

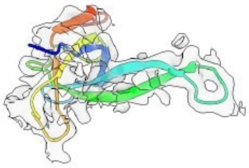

**uS17 (chain q)**
residues 7–88, 82 modelled

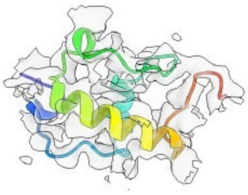

**bS18 (chain r)**
residues 29–94, 66 modelled

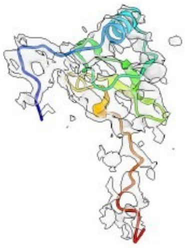

**uS19 (chain s)**
residues 1–87, 87 modelled

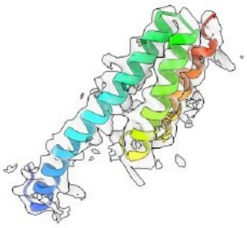

**bS20 (chain t)**
residues 1–88, 88 modelled

### R. pickettii K-288 70S/HPF (continued)

Rpickettii_70S-HPF_v8c (map J540, 3.62 Å)

Rainbow: N-terminus (blue) to C-terminus (red). Grey: cryo-EM density within 2.5 Å of the chain, contoured at half the median density at rRNA C4' atoms. Each chain is viewed face-on and scaled to fit, so sizes are not comparable.

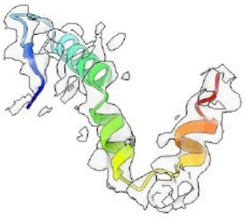

**bS21 (chain u)**
residues 1–50, 50 modelled

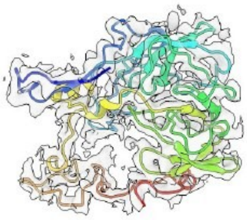

**uL2 (chain C)**
residues 1–275, 275 modelled

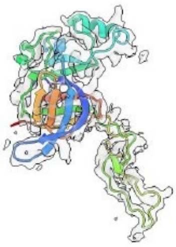

**uL3 (chain D)**
residues 1–213, 213 modelled

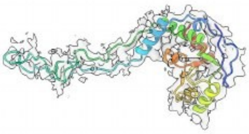

**uL4 (chain E)**
residues 1–206, 206 modelled

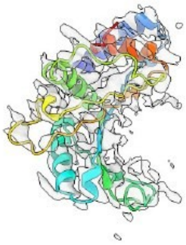

**uL5 (chain F)**
residues 2–180, 179 modelled

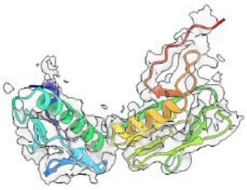

**uL6 (chain G)**
residues 1–175, 175 modelled

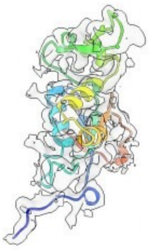

**uL13 (chain J)**
residues 1–142, 142 modelled

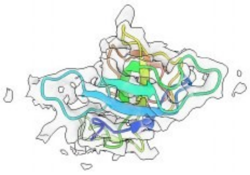

**uL14 (chain K)**
residues 1–122, 122 modelled

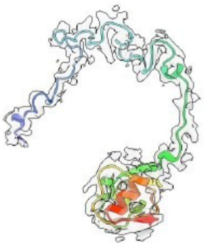

**uL15 (chain L)**
residues 1–143, 143 modelled

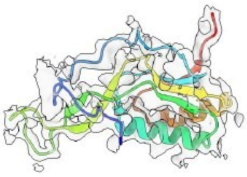

**uL16 (chain M)**
residues 1–137, 137 modelled

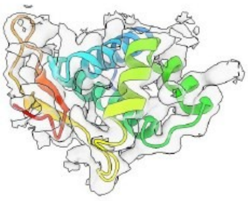

**bL17 (chain N)**
residues 1–120, 120 modelled

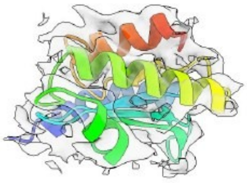

**uL18 (chain O)**
residues 1–118, 118 modelled

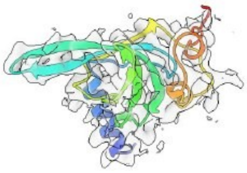

**bL19 (chain P)**
residues 1–121, 121 modelled

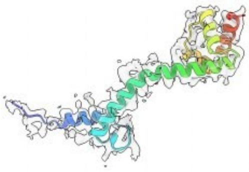

**bL20 (chain Q)**
residues 1–118, 118 modelled

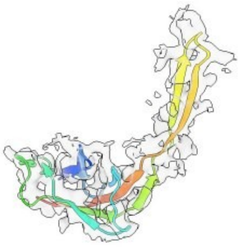

**bL21 (chain R)**
residues 1–103, 103 modelled

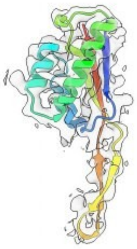

**uL22 (chain S)**
residues 1–109, 109 modelled

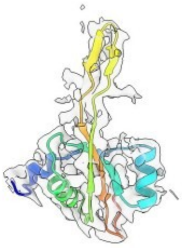

**uL23 (chain T)**
residues 4–99, 96 modelled

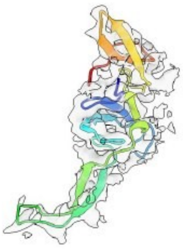

**uL24 (chain U)**
residues 1–102, 102 modelled

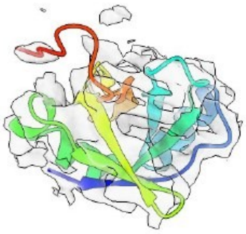

**bL25 (chain V)**
residues 1–102, 102 modelled

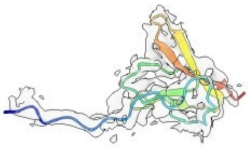

**bL27 (chain W)**
residues 10–86, 77 modelled

### R. pickettii K-288 70S/HPF (continued)

Rpickettii_70S-HPF_v8c (map J540, 3.62 Å)

Rainbow: N-terminus (blue) to C-terminus (red). Grey: cryo-EM density within 2.5 Å of the chain, contoured at half the median density at rRNA C4' atoms. Each chain is viewed face-on and scaled to fit, so sizes are not comparable.

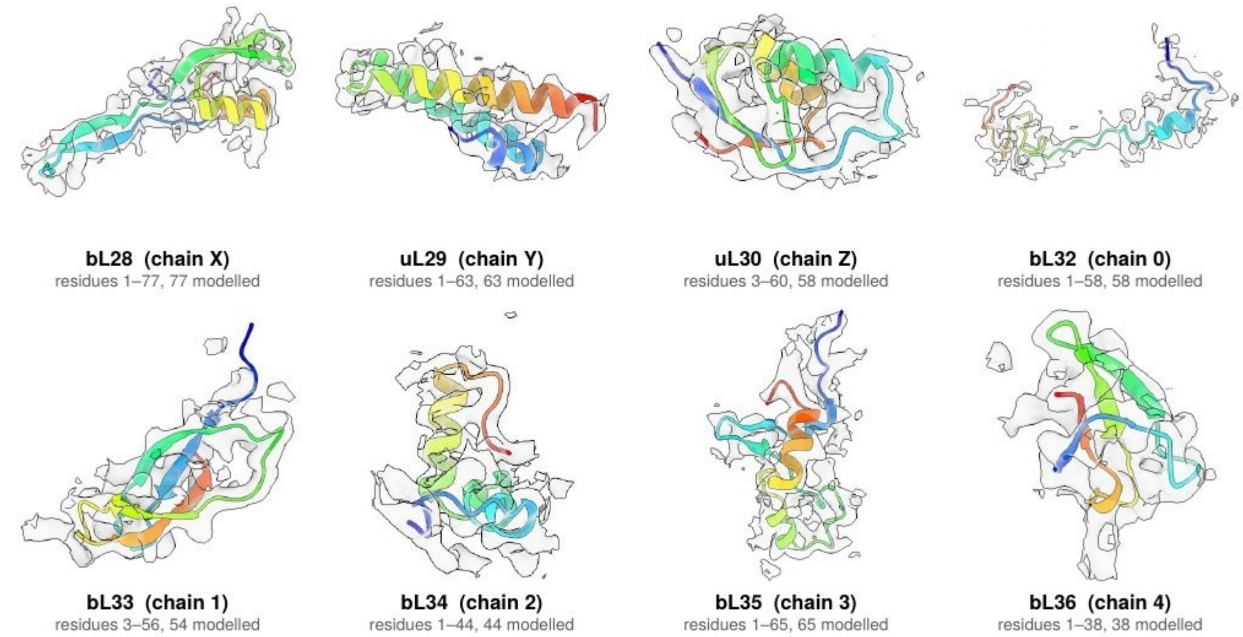


**Figure S9 | Examples of cryo-EM density for individual protein chains. Each panel shows one modelled protein chain together with the cryo-EM density within 2.5 Å of that chain, contoured at half the median density at rRNA C4′ atoms. Chains are coloured from the N-terminus (blue) to the C-terminus (red), viewed face-on and scaled individually to fit, so panel sizes are not comparable between chains. Residue ranges and the number of modelled residues are given beneath each panel.**

**Table S1 | Cryo-EM data collection, refinement and validation statistics.**

| | ***E. coli***<br>70S bound to HPF and E-tRNA non-rotated | ***E. coli***<br>70S bound to HPF and E-tRNA rotated | ***R. pickettii***<br>70S bound to HPF | ***A. baumannii***<br>70S bound to HPF and E-tRNA | ***E. coli* + neomycin**<br>70S bound to HPF/RaiA and E-tRNA | ***E. coli* + neomycin**<br>70S bound to E-tRNA and neomycin |
|---|---|---|---|---|---|---|
| **Data collection and processing** | | | | | | |
| Microscope | Krios | Krios | Krios | Krios | Krios | Krios |
| Voltage (kV) | 300 | 300 | 300 | 300 | 300 | 300 |
| Detector | Falcon 4 | Falcon 4 | Falcon 4 | Falcon 4 | Falcon 4 | Falcon 4 |
| Magnification | 105,000 | 105,000 | 130,000 | 130,000 | 130,000 | 130,000 |
| Electron exposure ($e^-/Å^2$) | 40.00 | 40.00 | 45.00 | 45.00 | 45.00 | 45.00 |
| Defocus range (μm) | −0.9 to −2.4 | −0.9 to −2.4 | −0.9 to −2.4 | −0.3 to −1.6 | −0.3 to −1.6 | −0.3 to −1.6 |
| Pixel size (Å) | 1.21 | 1.21 | 0.931 | 0.95 | 0.95 | 0.95 |
| Micrographs (no.) | 6,479 | 6,479 | 3,258 | 7,609 | 11,952 | 11,952 |
| Symmetry imposed | C1 | C1 | C1 | C1 | C1 | C1 |
| Final particle images (no.) | 33,402 | 13,282 | 21,734 | 36,397 | 70,994 | 82,496 |
| Map resolution (Å), FSC = 0.143 | 2.91 | 3.48 | 3.62 | 3.05 | 2.69 | 2.71 |
| cryoSPARC job | P84 J250 | P84 J251 | P85 J540 | P86 J113 | P88 J282 | P88 J257 |
| EMDB ID | | | | | | |
| **Refinement** | | | | | | |
| **Initial model used** | | | | | | |
| Model resolution (Å) | 2.9 | 3.45 | 3.59 | 3.03 | 2.68 | 2.69 |
| FSC threshold | 0.143 | 0.143 | 0.143 | 0.143 | 0.143 | 0.143 |
| Map sharpening B factor (Å2) | | | | | | |
| **Model composition** | | | | | | |
| Non-H atoms | 144,014 | 142,728 | 140,132 | 82,649 | 144,014 | 141,160 |
| Protein residues | 5,722 | 5,572 | 5,633 | 3,062 | 5,722 | 5,617 |
| Nucleotides | 4,628 | 4,620 | 4,479 | 2,762 | 4,628 | 4,484 |
| Ligands | 0 | 0 | 5 (MG 5) | 160 (MG 159, ZN 1) | 0 | 172 (NMY 1, MG 170, ZN 1) |
| **B factors (Å2), min/max/mean** | | | | | | |
| Protein | 32.11/235.47/93.77 | 38.05/547.17/142.29 | 60.23/169.75/100.80 | 29.67/267.03/91.35 | 34.71/202.06/87.44 | 24.66/355.14/105.98 |
| Nucleotides | 33.01/400.94/94.70 | 43.87/891.01/145.74 | 60.44/450.40/107.26 | 31.10/507.41/104.80 | 33.00/314.24/88.46 | 25.91/550.23/99.30 |
| Ligands | | | 83.44/131.01/108.90 | 27.43/217.94/64.65 | | 37.89/225.42/82.70 |
| **R.m.s. deviations** | | | | | | |
| Bond lengths (Å) | 0.005 | 0.006 | 0.002 | 0.003 | 0.005 | 0.003 |
| Bond angles (°) | 0.657 | 0.783 | 0.475 | 0.529 | 0.618 | 0.608 |
| **Validation** | | | | | | |
| MolProbity score | 2.37 | 2.81 | 2.4 | 2.33 | 2.26 | 2.69 |
| Clashscore | 5.78 | 13.39 | 11.56 | 6.83 | 4.59 | 9.26 |
| Poor rotamers (%) | 5.27 | 5.98 | 5.77 | 5.08 | 5.23 | 5.45 |
| **Ramachandran plot** | | | | | | |
| Favored (%) | 91.57 | 88.51 | 96.32 | 93.65 | 92.19 | 85.92 |
| Allowed (%) | 8.2 | 11.3 | 3.65 | 6.22 | 7.65 | 13.05 |
| Disallowed (%) | 0.23 | 0.18 | 0.04 | 0.13 | 0.16 | 1.03 |

**Data S1 | Cryo-EM maps and atomic models. All maps and models reported in this study are available at https://drive.google.com/drive/folders/1MIbZfU6xtRvm4_6kphqOJ0i3fsxqv4L9?usp=sharing**
